# Decoupling Coverage, Selection, and Ligand Placement in Open-Source Biomolecular Co-Folding of Molecular Glue Ternary Complexes

**DOI:** 10.64898/2026.12.26.776929

**Authors:** Shuai Wu, Zhijun Wang

**Author notes:** **Correspondence:** Shuai Wu.

## Abstract

A top-ranked co-folding prediction can fail because the model never samples the correct protein interface, ranks it poorly or misplaces the ligand. We separated these outcomes in a retrospective benchmark of five open-source checkpoints on 105 ternary complexes. Among 33 molecular glues released after all five structural training cutoffs, pools of 30 predictions recovered 22 interfaces. After accounting for incomplete references, 14 pools contained a pose with both a correct interface and a target-facing ligand RMSD below 2.0 Å. For six non-classical, non-covalent glues without sequence, topology or swap-donor overlap with the reranker training panel, only one pool contained a correct interface. Chai-1 had the highest family-averaged success rate among default selectors (33.78%, 11/33 hits). A frozen counterfactual reranker selected 7/33 hits (13.99%). Boltz-2 accounted for 21 of 25 high-confidence interface errors in which the native ligand conferred little or no confidence advantage over decoys. In ten DDB1–CDK12 complexes, including Cyclin K increased Boltz-2 interface recovery from zero to six despite lower confidence. Restrained minimization reduced steric clashes but corrected only 1 of 76 misplaced ligands at initially correct interfaces and moved 7 of 189 initially accurate ligands to ≥ 2.0 Å. These results distinguish failures that ranking can address from those that require different inputs or better sampling.

## Introduction

Molecular glues stabilize contacts between an E3 ubiquitin ligase or other presenter protein and a target (Cowan, 2026; Słabicki et al., 2020; Kozicka et al., 2024). Bivalent proteolysis-targeting chimeras (PROTACs) connect two binding groups through a linker. Monovalent and macrocyclic glues remodel the surface that recruits the target, making the relative orientation of both proteins critical (Hsia et al., 2024; Y. Li et al., 2026).

Recent structures extend the range of interfaces available for benchmarking. They include new cereblon (CRBN) substrates (Petzold et al., 2025; Ojeda et al., 2026; Shaum et al., 2026), non-macrocyclic FKBP12 glues (Zandi et al., 2026), and complexes involving FBXO22, DCAF16, TRIM21, DCAF11 and VHL (Robertson et al., 2026; Spiteri et al., 2026; Hinshaw et al., 2026; Yoon et al., 2026; Bushman et al., 2026). CypA–RAS(ON) inhibitors provide a distinct macrocyclic series (Burnett et al., 2026; Seamon et al., 2026; Thompson et al., 2026). Ligase choice also affects resistance (Kachhadiya et al., 2027). Interaction maps (Galli et al., 2026; D. Li et al., 2026) and curated databases (Ge et al., 2026; X. Wang et al., 2026; Zhu et al., 2026; Rao et al., 2026; Liu et al., 2023) now support comparisons across ligases.

Co-folding methods have progressed from AlphaFold-Multimer and AlphaFold 3 (Evans et al., 2021; Abramson et al., 2024) to open-source models including Boltz-1 and Boltz-2 (Wohlwend et al., 2024; Passaro et al., 2025), Chai-1 (Chai Discovery et al., 2024), Protenix (ByteDance AML AI4Science Team et al., 2025) and OpenFold 3 (Ahdritz et al., 2024; Nelen et al., 2026; The OpenFold3 Team, 2026). Accuracy varies with training overlap and binding mode (Xiao et al., 2026; Chen et al., 2026). Molecular glue benchmarks show that confidence ranking often overlooks accurate candidates (Liao, 2026; Liao et al., 2026). Familiar interfaces can dominate predictions (Brunner et al., 2026; Skolnick et al., 2026), and even template-guided models can misplace the far end of a ligand (J. Wang et al., 2026).

A single Top-1 score leaves an important question open. Would better ranking recover a useful pose from the candidates already sampled? PanGlue evaluates five open-source checkpoints across 105 complexes from 15 ligase or presenter families. We first ask whether any prediction recovers the interface, then whether the selected pose does so, and finally whether that same pose places the ligand correctly. We also examine how input composition and physical refinement affect these outcomes.

## Results

### Interface accuracy and confidence across five checkpoints

The benchmark included 73 molecular glues, 30 PROTACs, one intramolecular bivalent glue and one engineered assembly (Fig. 1A and Tables S5 and S6). The first two release tiers (T0 and T1) supplied 26 training complexes for the reranker. Of the 105 complexes, 48 were released after all five structural training cutoffs. This temporal holdout, Tier 3 (T3), included 33 molecular glues.

**Figure 1.**
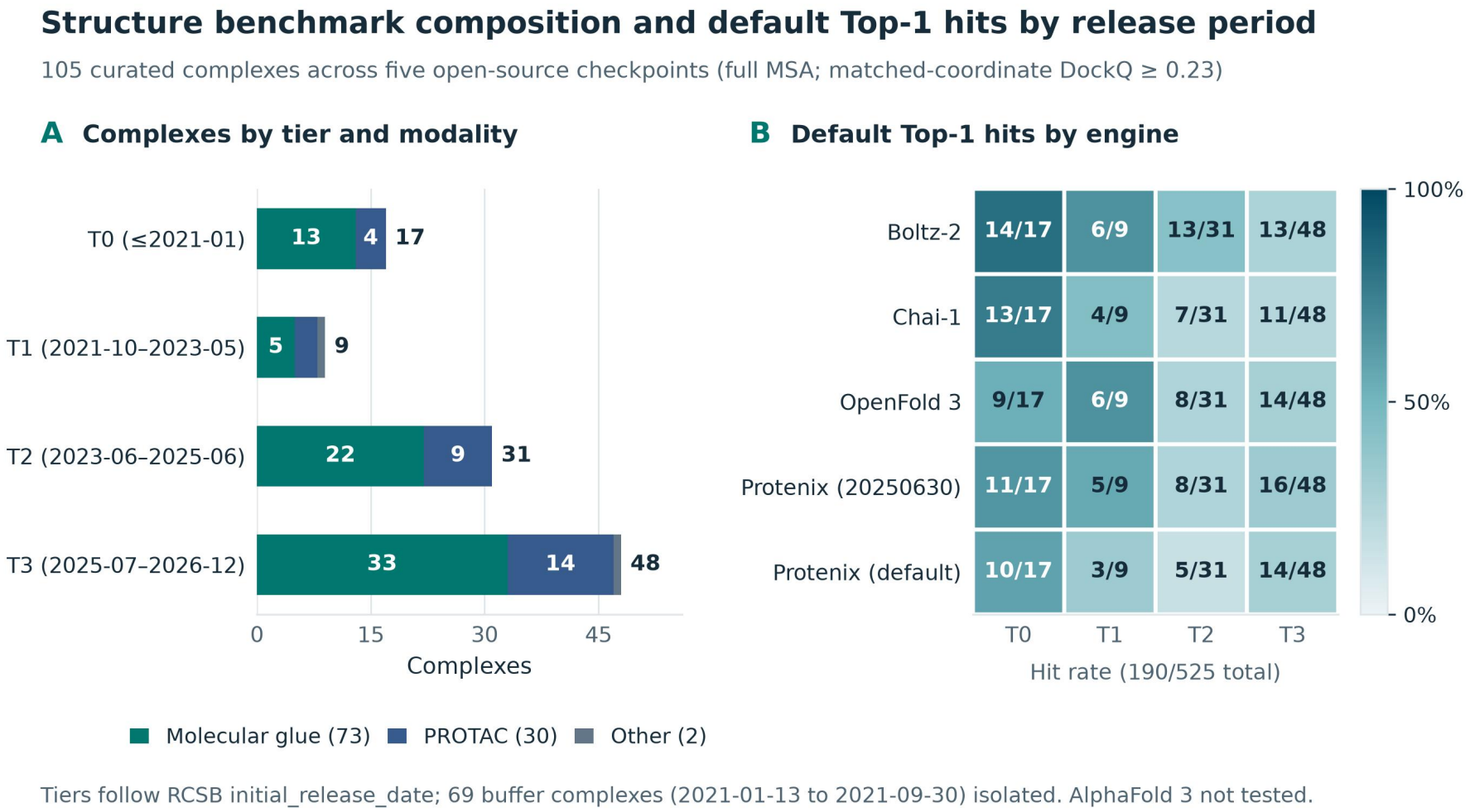
Structure benchmark composition and default Top-1 hits by release period. Panel A groups 105 complexes by chemical modality and release tier. The temporal buffer excludes 69 structures released between the first two cutoffs. Panel B shows the number and fraction of default full-MSA predictions with interface DockQ ≥ 0.23 for each checkpoint.

An interface hit required DockQ ≥ 0.23. With the E3 or presenter fixed for superposition, the five checkpoints recovered 190 of 525 default Top-1 interfaces, including 143 of 365 glue predictions (Fig. 1B and Table 1B). Relative to the matched-coordinate scores, official DockQ v2.1.3 rescoring changed 26 of 3,150 binary calls, including 24 of 750 in complexes with a longer target chain. Six default Top-1 calls changed, reducing the hit count from 190 to 186. Chai-1 moved ahead of OpenFold 3 by hit count (35 vs. 37 with fixed E3, 36 vs. 35 with official DockQ). Boltz-2 led by family macro-average with fixed E3 (22.62% vs. 21.98% for Chai-1). Chai-1 led under official DockQ (22.65% vs. 21.95% for Boltz-2).

**Table 1.**
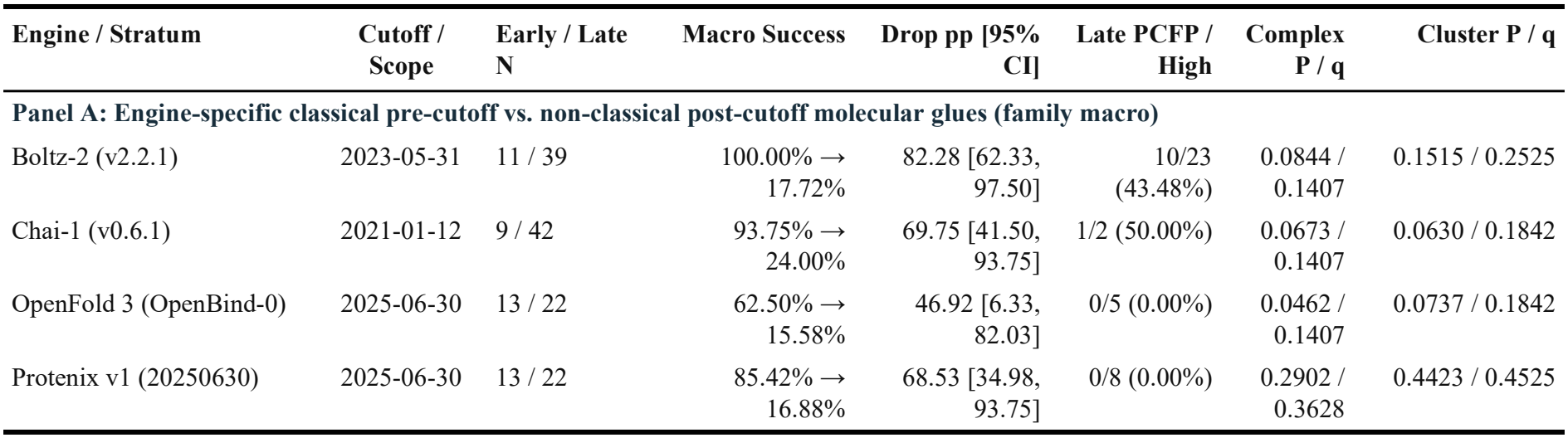
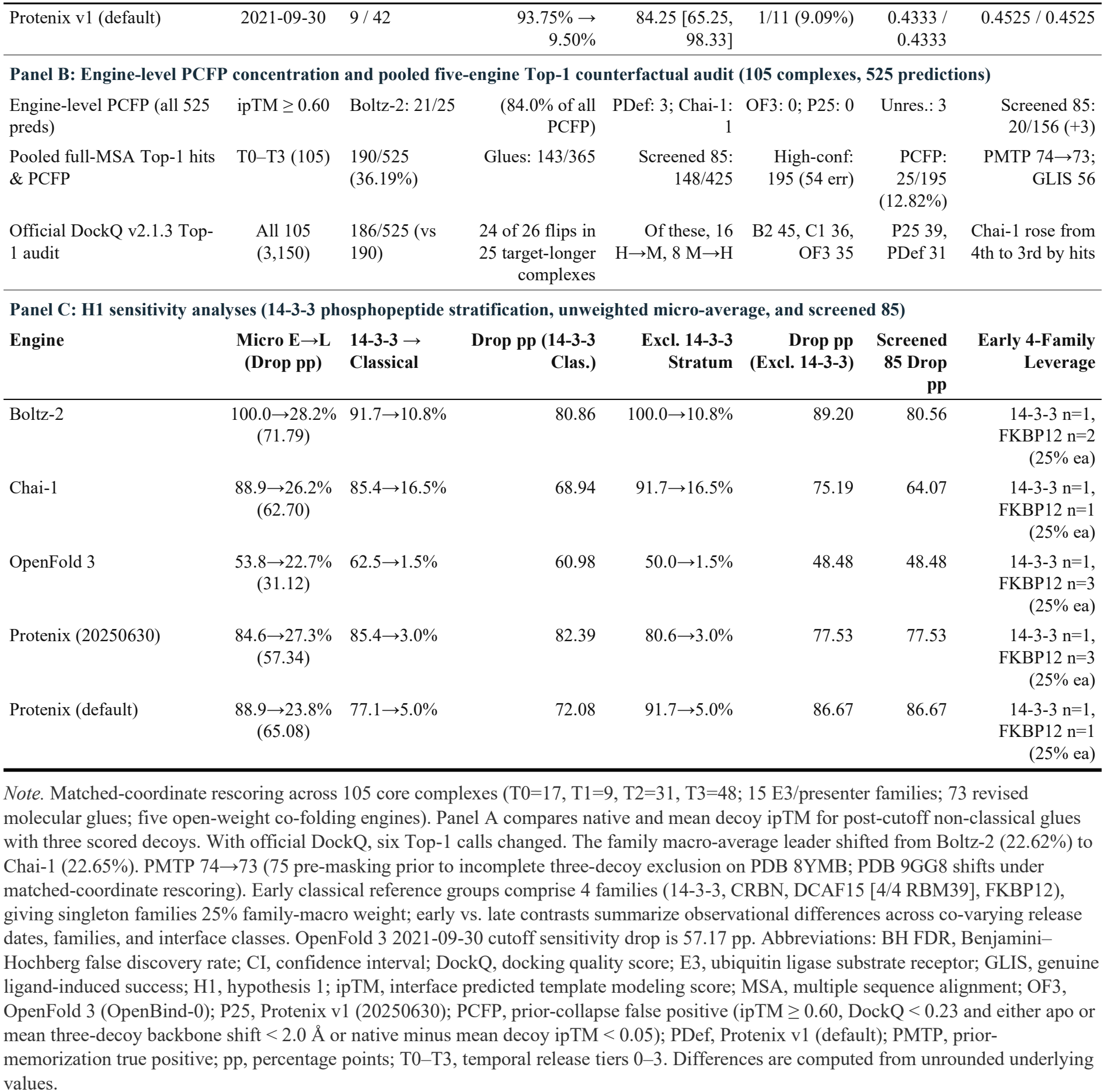
Core Benchmark Composition, Five-Engine H1 Contrasts, Engine-Level PCFP Concentration, and Stratification Sensitivity.

For each checkpoint, the family-averaged hit rate was lower on post-cutoff non-classical glues than on pre-cutoff classical glues. Differences ranged from 46.92 to 84.25 percentage points with CypA–RAS(ON) analyzed separately (Fig. 2A and Table 1A). The early group comprised only four families, each contributing a quarter of the average. The decline persisted after excluding 14-3-3 complexes and under unweighted averaging (Table 1C). Release date, family and interface type varied together.

**Figure 2.**
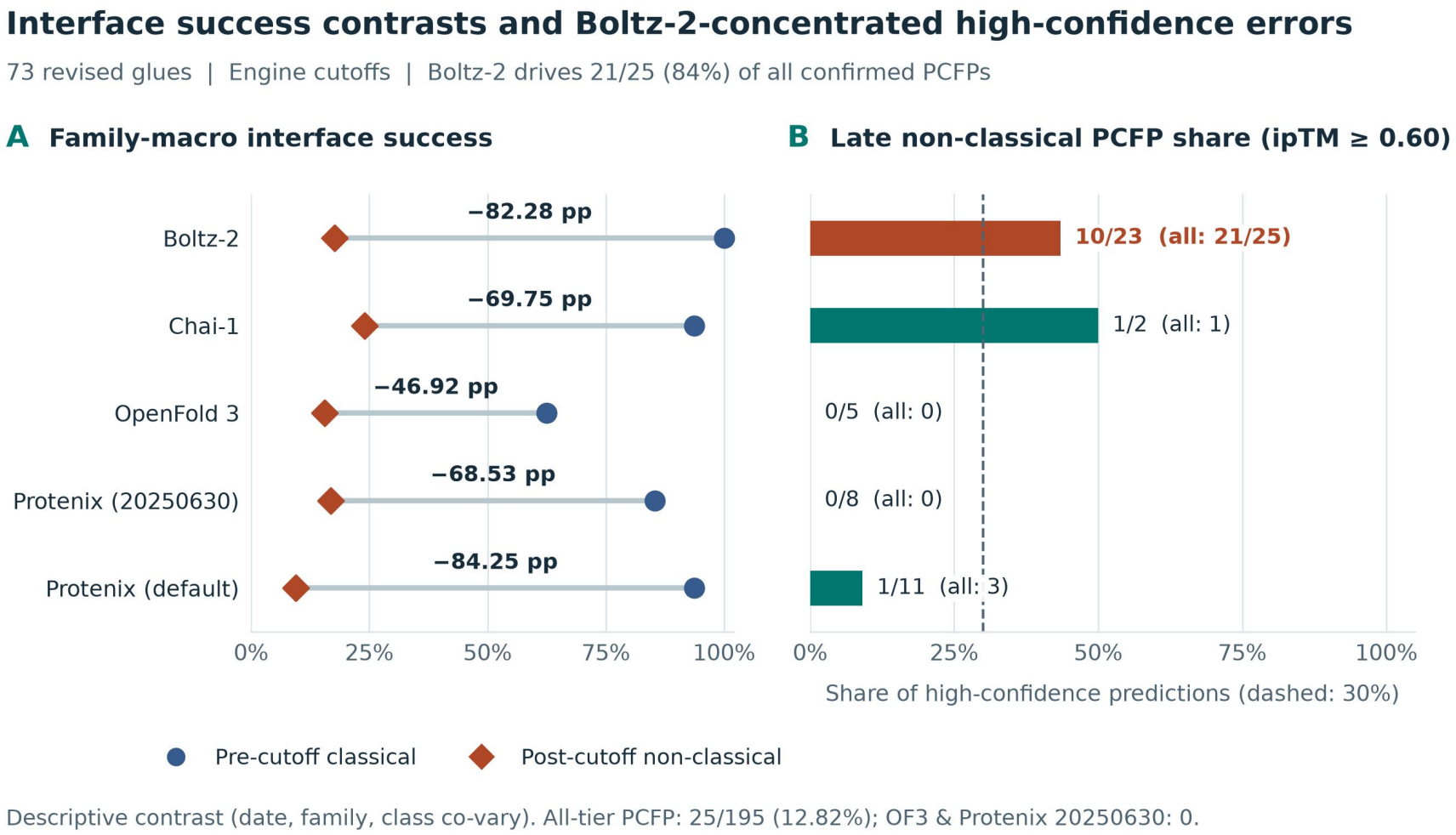
Interface success contrasts and Boltz-2-concentrated high-confidence errors. Panel A compares family-averaged hit rates for pre-cutoff classical glues (blue circles) and post-cutoff non-classical glues (rust diamonds). CypA–RAS(ON) is analyzed separately. Panel B shows the fraction of high-confidence predictions (ipTM ≥ 0.60) meeting PCFP criteria in the late non-classical group. The dashed line marks 30% for reference.

Of 195 predictions with high interface confidence (ipTM ≥ 0.60), 54 missed the interface. Of these errors, 25 met the criteria for a prior-collapse false positive (PCFP). In all 25, the native ligand’s ipTM minus the mean decoy ipTM was below 0.05. In eight, the decoys scored more than 0.05 higher. Three additional cases remained unresolved. Boltz-2 accounted for 21 of the 25 confirmed cases, Protenix default for three and Chai-1 for one (Fig. 2B and Table 1B). The three decoys included at least one record from outside ChEMBL for 73 of 105 complexes and 14 of the 25 confirmed PCFP cases. The decoys lacked experimental confirmation as non-binders for these complexes. Among non-classical molecular glues released after each checkpoint’s training cutoff, paired comparisons of native-ligand ipTM with mean decoy ipTM yielded Benjamini–Hochberg-adjusted q ≥ 0.1407 across the five checkpoints (Table 1A).

### Sampling and selection on the temporal holdout

We pooled 30 candidates per complex to measure the upper limit of selection. At least one candidate recovered the interface in 32 of 48 T3 complexes, including 22 of 33 glues (51.19% family macro-average, 95% CI 20.83–79.76%). Adding five shallow-MSA predictions to the 25 predictions based on full multiple sequence alignments (MSAs) left coverage unchanged (Fig. 3A and Table 2A).

**Figure 3.**
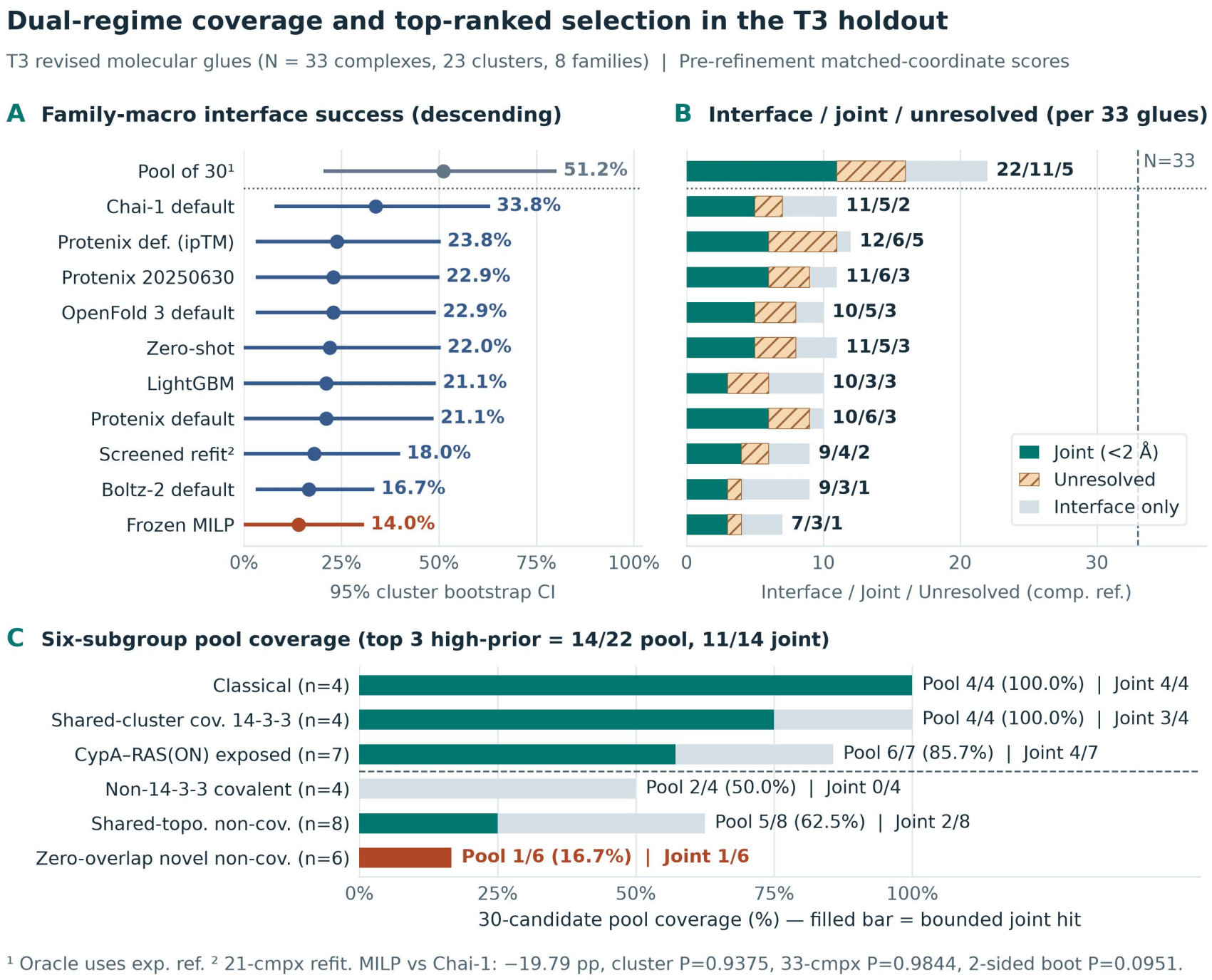
Dual-regime coverage and top-ranked selection in the T3 temporal holdout. The 33 T3 glues span 23 sequence clusters and eight families. Panel A shows family macro-averages and 95% bootstrap intervals for the candidate pool and each selector. Panel B counts joint hits (teal), unresolved ligand placements (hatched) and interface-only hits (gray) using complete references. Joint hits require DockQ ≥ 0.23 and target-facing RMSD < 2.0 Å in the same unrefined pose. Panel C compares pool coverage and joint hits by subgroup after accounting for observed atoms and the 36JQ lower bound.

**Table 2.**
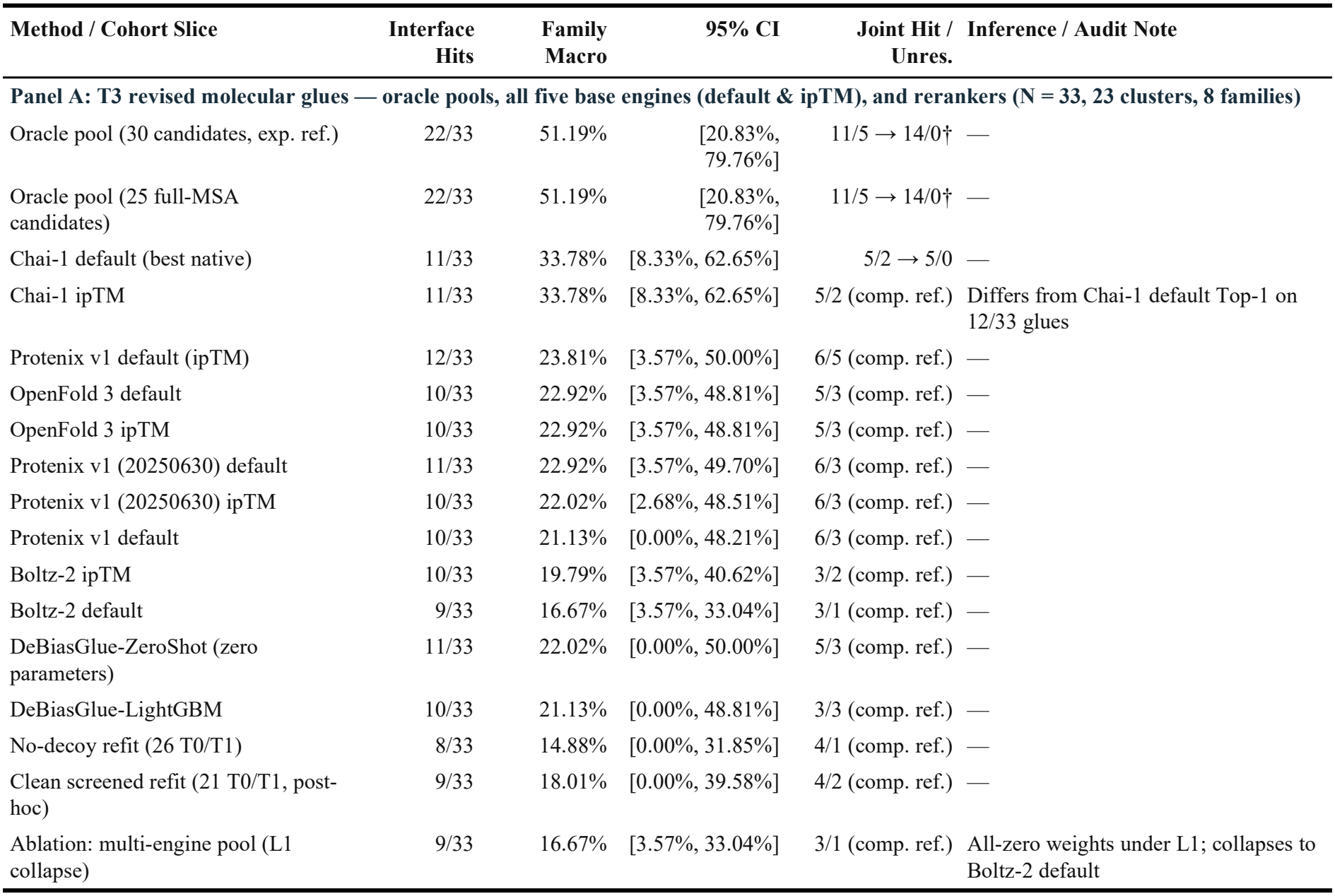
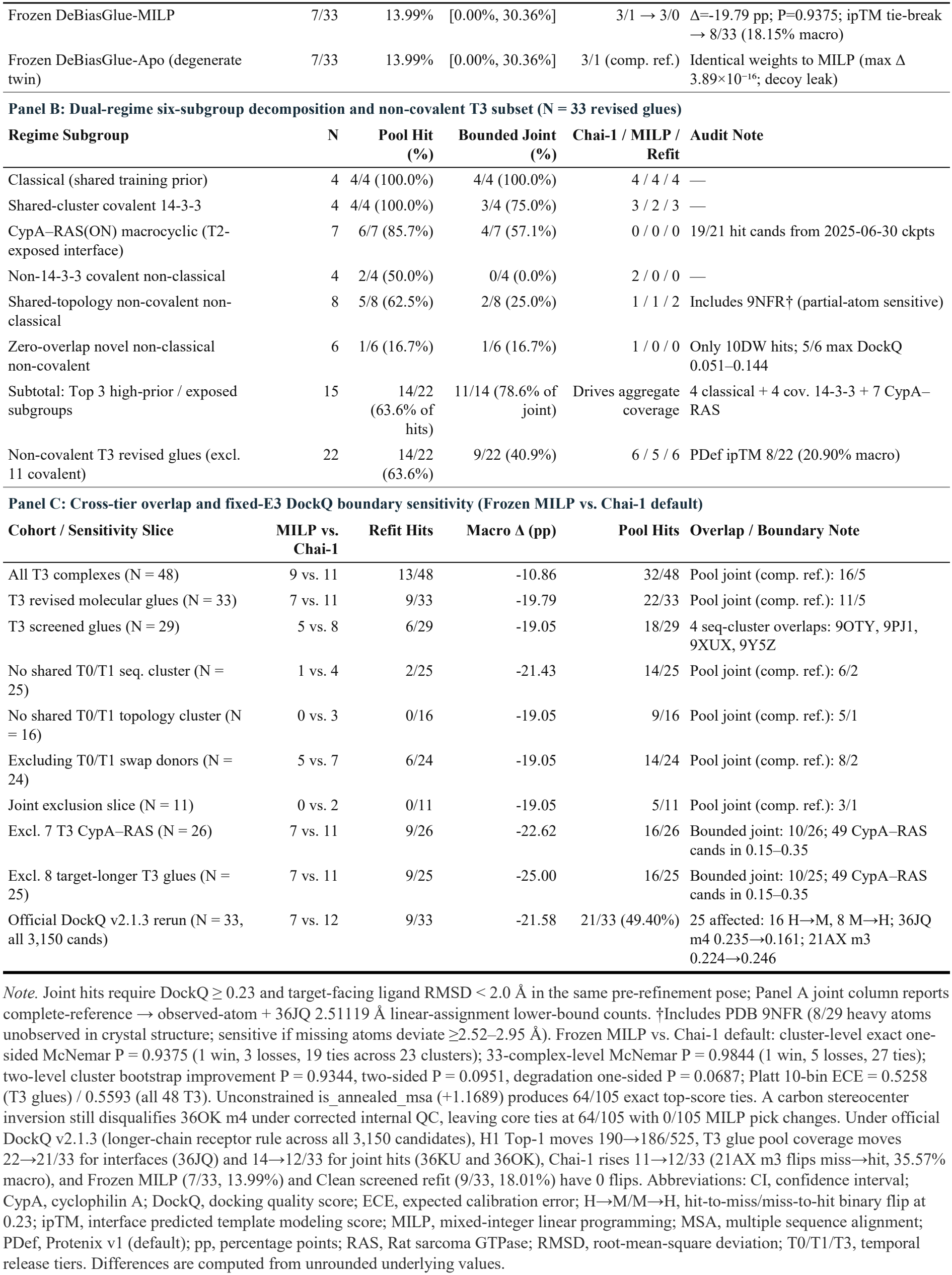
Temporal Holdout (T3) Five-Engine Coverage, Reranking Selection, Dual-Regime Subgroup Breakdown, and Boundary Sensitivity.

A joint hit required both a correct interface and a target-facing ligand RMSD < 2.0 Å in the same unrefined pose. Complete ligand references confirmed 11 joint hits among the 33 glues and left five unresolved (Fig. 3B). Using observed atoms and a lower bound for one chemically invalid prediction resolved the count to 14 of 33, as detailed below.

Three groups accounted for 14 of the 22 interface hits and 11 of the 14 joint hits. The pools recovered interfaces for all four classical glues, including CRBN–CK1α (9OTY), modeled here with only one of its two ligands (Dippon et al., 2026). They also recovered interfaces for all four covalent 14-3-3 glues sharing a sequence cluster with earlier structures and six of seven CypA–RAS(ON) macrocycles. Coverage fell to two of four for the other covalent glues and five of eight for non-covalent glues with shared topology (Fig. 3C and Table 2B).

To examine unfamiliar interfaces, we excluded T0/T1 sequence clusters, shared interface topologies and swap donors, then removed classical glues, CypA–RAS(ON) macrocycles, covalent glues and engineered constructs such as the tethered 23SR complex (Pei et al., 2026). Only one of the six remaining non-classical, non-covalent glues yielded a hit. Eight candidates recovered the CRBN–KAT2A interface in 10DW (Ojeda et al., 2026). For the other five complexes, the best DockQ ranged from 0.051 to 0.144. Across all 22 non-covalent T3 glues, the pools yielded 14 interface and nine joint hits.

Chai-1 default achieved the highest family macro-average among the base selectors (33.78%, 95% CI 8.33–62.65%), with 11 interface hits and five joint hits among 33 glues. Protenix default ranked by ipTM recovered more interfaces in absolute terms (12/33) but had a lower macro-average (23.81%). Chai-1 recovered both FBXO22 interfaces, which together carried one eighth of the family weight, and missed all seven CypA–RAS(ON) complexes.

The frozen mixed-integer linear programming reranker (DeBiasGlue-MILP) selected seven interface hits and three joint hits. Its family macro-average of 13.99% was 19.79 percentage points below Chai-1 (MILP minus Chai-1, 95% CI −45.83 to 0.00, two-sided bootstrap P = 0.0951). The one-sided cluster test for improvement gave one win, three losses and 19 ties (P = 0.9375). Zero-shot ranking and monotone LightGBM reached 22.02% and 21.13%, respectively.

With official DockQ, 36JQ lost its only interface hit, reducing pool coverage from 22/33 to 21/33. Joint coverage fell from 14/33 to 12/33 because 36KU and 36OK lost their qualifying poses. The Chai-1 selection for 21AX crossed above threshold, raising its interface hit count to 12/33 (35.57% family macro-average). The frozen reranker retained its seven hits (Table 2C).

The frozen reranker favored the shallow-MSA channel on 21 of 33 T3 glues. All 525 shallow-MSA candidates lacked counterfactual and cross-engine consensus features. The positive weight on the channel indicator more than offset the penalty for missing features. Top scores tied on 64 of 105 complexes, leaving row order to determine the selection. Breaking ties with ipTM recovered one additional T3 glue, 9DU1. The nominally apo-only analysis also retained a consensus feature computed after filtering on decoy results. It reproduced the frozen weights.

The original training set used 11 T3 ligands as swap donors. A post-hoc refit on 21 screened T0/T1 complexes excluded shallow-MSA candidates, decoy features and cross-tier swaps. It recovered 11/13 training glues in leave-one-family-out validation and 9/33 T3 glues (18.01% family macro-average). Six of the frozen reranker’s seven T3 hits shared sequence clusters with T0/T1. After excluding overlap in sequence clusters, interface topology and swap donors, the pool covered 5/11 interfaces. Chai-1 selected two, and both fitted rerankers selected none (Table 2C).

### Cyclin K changes the predicted DDB1–CDK12 interface

Restoring missing polymer segments and modified residues in 19 complexes increased Boltz-2 Top-1 hits from seven to eight. This small net change combined three gains in 14-3-3 with two losses in DDB1–CDK12 (Fig. S1A and Tables 3A and S1A).

In 14-3-3 complexes, restoring phosphoserine and, in 6NV2, cysteine sulfenic acid increased hits from 5/8 to 8/8 without changing polymer length. The models still omitted covalent bonding and 14-3-3 dimerization. Restoring a buffer-derived modification in VHL–BAZ2B (29HO) left the interface incorrect (Cheng-Sánchez et al., 2026).

In the ten DDB1–CDK12 complexes, the initial two-chain restoration reduced Top-1 hits from two to zero. All 50 predictions rotated CDK12, exposing its Cyclin K binding site to DDB1. The restoration also introduced gaps in the MSA and an artificial peptide bond across the DDB1 deletion.

To isolate the effect of Cyclin K, we repeated the comparison with full MSAs and the recombinant DDB1 linker in both arms (Fig. S1B and Table S1B). Without Cyclin K, none of the 50 predictions recovered the interface. Median Top-1 CDK12 rotation was 94.5° despite a median DDB1–CDK12 ipTM of 0.830.

Adding Cyclin K reduced the median rotation to 19.6° and increased median Top-1 DockQ from 0.0337 to 0.2932 (paired Wilcoxon P = 0.0039). Nine complexes left the rotated orientation and six reached the interface threshold. The best DockQ among five predictions improved in all ten (P = 0.00195). Median DDB1–CDK12 ipTM fell to 0.600 even as the predicted interfaces improved.

### Refinement reduces clashes but rarely corrects ligand placement

Restrained OpenMM 8 minimization completed for 819 of 840 poses (Fig. 4A and Table 3B). Ligand-loading anomalies occurred in 18 of 21 failures and 15 of 819 completed runs (odds ratio 321.6, Fisher exact P = 2.32×10⁻²⁵). Among completed pairs, corrected internal geometry checks passed for 203 poses before refinement and 594 afterward. Interface hits changed little, from 299 to 298. In 804 pairs with comparable individual checks, protein–ligand clashes fell from 200 to six and stereochemical mismatches from 189 to 188.

**Figure 4.**
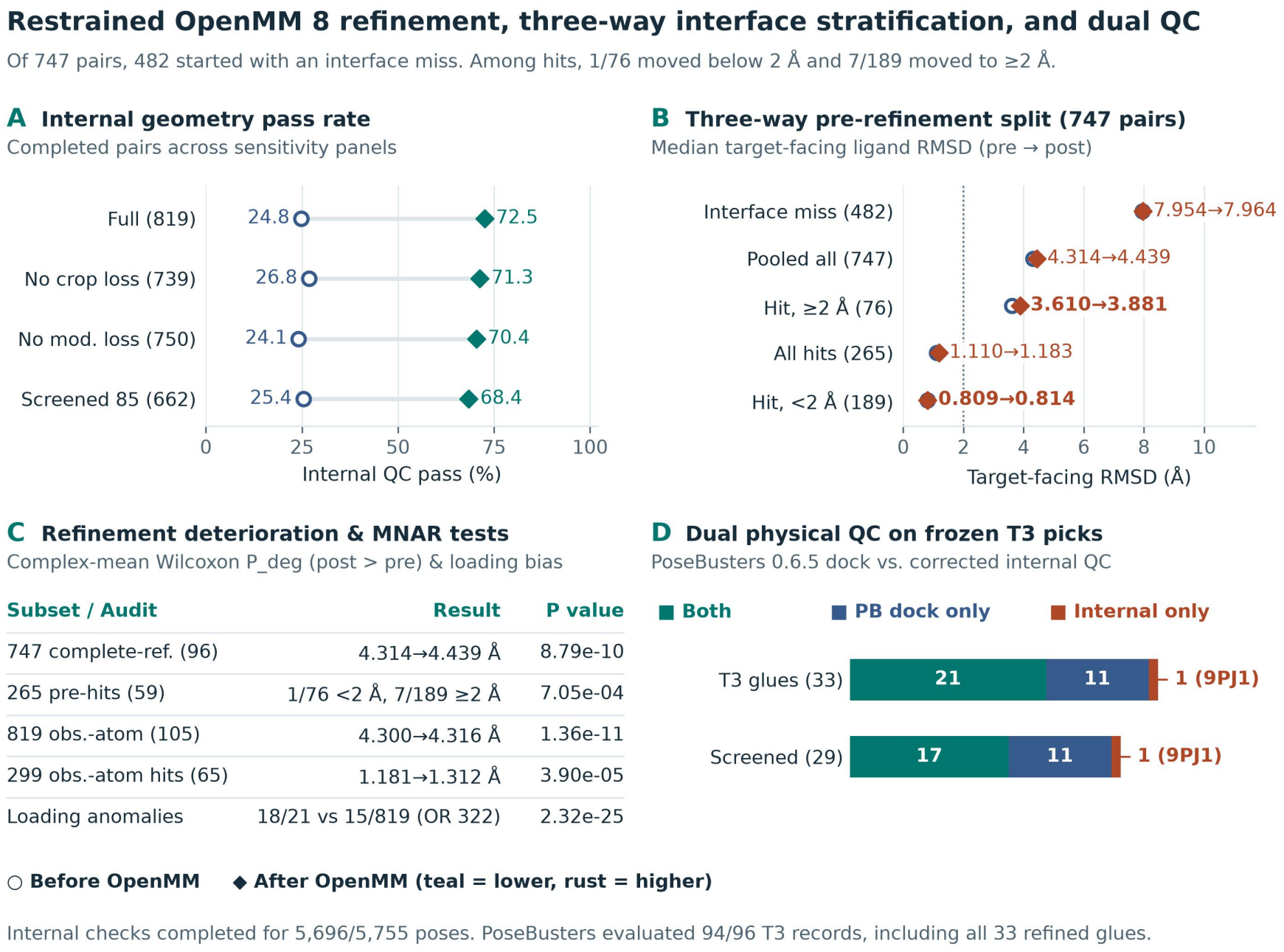
Restrained OpenMM 8 refinement, three-way interface stratification, and dual physical QC. Panel A compares internal geometry checks before and after refinement. Correcting the clash and stereochemistry rules changed the initial count from 204 to 203 of 819 and left the final count at 594. Panel B groups the 747 complete-reference pairs by initial interface recovery and ligand placement. Panel C reports one-sided Wilcoxon tests for increased RMSD using complex means and a two-sided Fisher exact test comparing ligand-loading anomalies in failed and completed runs. Panel D compares PoseBusters dock and corrected internal checks on the 33 refined T3 glue poses selected by the frozen reranker and the subset of 29 that passed input screening.

**Table 3.** Input-Restoration Perturbation, Three-Way OpenMM 8 Refinement Evaluation, Missing-Ligand Sensitivity, and Dual QC Audit.

| **Analysis / Subgroup** | **N / Pairs** | **Pre → Post / Metric 1** | **Transition / Metric 2** | **Summary / Metric 3** | **Mechanistic / Statistical Audit** |
|---|---|---|---|---|---|
| **Panel A: Boltz-2 input restoration on unified full-polymer experimental reference (19 complexes, 95 poses)** |  |  |  |  |  |
| All 19 affected complexes | 19 | 7/19 → 8/19 | +3 / −2 | +0.0170 | 5-pose pool: 9 → 8 |
| 14-3-3 (in-place SEP / CSO, 0 gap MSA) | 8 | 5/8 → 8/8 | +3 / −0 | +0.1677 | Homodimer & covalent bonds omitted |
| DDB1–CDK12 (TPO + stitched, 0-MSA, no CycK) | 10 | 2/10 → 0/10 | +0 / −2 | +0.0048 | 50/50 rotated 91–156°; 22% zero-MSA; ΔBPB stitch |
| DDB1–CDK12 clean 2-chain (full MSA, no CycK) | 10 | 0/10 (Max-5: 0/10) | Med. DockQ 0.0337 | Rot 94.5° / 14.65 Å | 10/10 locked in false attractor; ipTM_AB hallucinated 0.830 |
| DDB1–CDK12 + Cyclin K 3-chain (full MSA) | 10 | 6/10 (Max-5: 6/10) | Med. DockQ 0.2932 | Δ=+0.2601 (P=0.0039) | Rot 19.6°; 9/10 escaped; Max-5 10/10 ↑ (P=0.00195); ipTM_AB 0.600 |
| VHL 29HO (buffer artifact CAS77, no EloB/C) | 1 | 0/1 → 0/1 | +0 / −0 | +0.0184 | Single-engine, single-seed post-hoc |
| **Panel B: OpenMM 8 physical refinement — three-way pre-refinement interface state evaluation and MNAR failure audit** |  |  |  |  |  |
| Pre-refinement interface miss (DockQ < 0.23) | 482/747 (64.52%) | 7.954 → 7.964 Å | Global protein misplacement | No interface gains | 5.0 kcal/mol/Å<sup>2</sup> backbone restraints prevent refolding |
| Pre-refinement interface hit & already < 2.0 Å | 189/747 | 0.809 → 0.814 Å | 7/189 pushed ≥ 2.0 Å | Degraded 3.70% | 7 initially accurate poses reached ≥ 2.0 Å |
| Interface hit, target-facing RMSD ≥ 2.0 Å | 76/747 | 3.6097 → 3.8805 Å | Only 1/76 rescued < 2.0 Å | Rescued 1.32% | Target rescue subset worsens in median error |
| All pre-refinement interface hits (complete ref.) | 265/59 cmpx | 1.110 → 1.183 Å | <2 Å: 189 → 183 | Anchor: 0.586→0.673 Å | Wilcoxon degrade P = 7.05e-04 |
| Pooled complete-ref. / observed-atom expanded | 747 (96) / 819 (105) | 4.314→4.439 / 4.300→4.316 Å | Δ=+0.045 / +0.053 Å | Obs hits (299): 1.181→1.312 Å | P_deg: 747=8.79e-10; 819=1.36e-11; 299=3.90e-05 |
| Completed pairs and 21/840 failures | 819/840 (21 fail) | QC: 203 → 594 of 819 | Hits: 299 → 298 | Load anom: 18/21 vs 15/819 | OR=321.6, P=2.32e-25; 9 match, 7 val., 2 vac., 1 kek., 1 chg., 1 NaN |
| **Panel C: Dual physical validation of refined T3 glue poses selected by frozen MILP** |  |  |  |  |  |
| T3 revised glues (N = 33) | 33 | PB dock: 32/33 | Internal (fixed): 22/33 (0 flips) | Both: 21/33 | 11 dock-only (all true C-chirality inversions); 9PJ1 m2 passes 0.75×VDW |
| T3 screened glues (N = 29) | 29 | PB dock: 28/29 | Internal (fixed): 18/29 (0 flips) | Both: 17/29 | PB dock omits chirality & PPI clash; 36OK m4 still fails C-chirality |

*Note.* Matched-coordinate rescoring covers 3,219 stored records across 19 complexes (6 threshold crossings, 2 holo). Panel B stratifies the 747 complete-reference paired poses by pre-refinement interface state before pooling; all Wilcoxon P\_deg values are one-sided complex-mean signed-rank tests in the deterioration direction (post minus pre > 0). Among the 21 OpenMM failures and 819 completed pairs, 18/21 and 15/819 pre-refinement ligand-loading failures were unassessed for protein–protein clashes (evaluated pairs: 2/3 vs. 399/804 with PPI clashes, two-sided Fisher P = 0.6222). The internal QC archive covers 5,755 structures (5,696 evaluated and 59 exceptions counted as failures). PoseBusters evaluated 94 of 96 planned checks on 48 T3 selections. 9NSN lacked both checks after a pre-refinement input error and a failed refinement. Panel C compares the two checks for the refined T3 glue subset. Among 819 completed pairs, pre-refinement internal pass shifts 204→203 (1 flip: 6HR2 m0) while post-refinement remains exactly 594/819 (0 flips); across frozen-MILP T3 picks, 0/33 revised glues and 0/29 screened glues flip (exact 22/33 internal, 21/33 both, 11/33 dock-only all carrying verified carbon stereocenter inversions; 9PJ1 m2 passes heavy-atom 0.75 × VDW; 36OK m4 still fails carbon chirality leaving 64/105 core ties unchanged). Abbreviations: CAS77, S-(dimethylarsenic)cysteine; CDK12, cyclin-dependent kinase 12; CSO, S-hydroxycysteine; DDB1, DNA damage-binding protein 1; DockQ, docking quality score; EloB/C, elongin B/C; ITT, intention-to-treat; MILP, mixed-integer linear programming; MNAR, missing not at random; MSA, multiple sequence alignment; OR, odds ratio; PB, PoseBusters; PPI, protein–protein interaction; QC, quality control; RMSD, root-mean-square deviation; SEP, phosphoserine; T3, temporal holdout tier 3; TPO, phosphothreonine; VDW, van der Waals; VHL, von Hippel–Lindau protein; ΔBPB, beta-propeller B deletion. Differences are computed from unrounded underlying values.

Of 747 pairs with complete ligand references, 482 already missed the protein interface. Among the 265 initial interface hits, refinement moved only 1 of 76 misplaced ligands below 2.0 Å target-facing RMSD. It moved 7 of 189 initially accurate ligands to ≥ 2.0 Å. Median RMSD among the 265 hits rose from 1.110 to 1.183 Å (one-sided Wilcoxon P = 7.05×10⁻⁴ across 59 complex means). Across all 747 pairs, the median rose from 4.314 to 4.439 Å (P = 8.79×10⁻¹⁰ across 96 complex means, Fig. 4B–C).

Nine complexes lacked complete ligand references. In seven, missing atoms were consistent with leaving groups lost upon covalent binding, including in 14-3-3 complexes (Pennings et al., 2026). The other two, 8BU1 and 9NFR, showed crystallographic disorder (Table S2). Restricting the comparison to mutually observed atoms included all 819 pairs. Median target-facing RMSD again increased, from 4.300 to 4.316 Å (P = 1.36×10⁻¹¹, Fig. S2B).

Observed atoms resolved four of the five uncertain T3 glue classifications. The remaining case, 36JQ, had a complete reference but a pentavalent carbon in its sole fixed-E3 interface hit. Even the most favorable element-matched assignment gave a lower bound of 2.51119 Å, ruling out a joint hit (Fig. S2A). The resulting 14 joint hits include 9NFR, where only ten target-facing atoms were observed. Missing atoms could change this classification.

The corrected internal checks returned results for 5,696 of 5,755 poses. We counted 59 evaluation exceptions as failures. PoseBusters evaluated 94 of the 96 planned pre– and post-refinement checks on the frozen reranker’s T3 selections (Fig. 4D and Table 3C). Of the 33 refined T3 glue poses selected by the frozen reranker, 32 passed PoseBusters dock checks, 22 passed internal checks and 21 passed both. All 11 poses passing only PoseBusters had inverted carbon stereocenters. The one pose passing only the internal checks, 9PJ1 (O’Leary et al., 2026), failed the hydrogen-inclusive clash test.

### Structural scores and downstream endpoints

#### External structure–activity relationships

The planned validation required at least 15 reviewed molecular glue series scored by the frozen reranker. None of the monovalent glue series passed assay and construct review. The ten eligible cellular series comprised 189 bivalent degraders. Nine series used CRBN (Extended Data Fig. 1 and Tables 4A and S3).

In this exploratory comparison, the median within-series Spearman correlation with cellular activity was −0.0567 for a composite of affinity and cooperativity energy and −0.0693 for native ipTM. The difference was +0.0125 (95% CI −0.266 to 0.202, exact sign-flip P = 0.46875). Restricting the analysis to eight series passing quality control (QC) reversed the difference to −0.1148. In two separate biophysical stabilization series, the composite gave correlations of +0.165 for CDC34A–Ub and −0.403 for FKBP12–FRB. Using negative ternary potential energy alone changed the latter to +0.247.

#### Cullin–RING ligase geometry

The 121-entry catalog contained no eligible low-degradation controls for monovalent molecular glues. The primary analysis of whether Cullin–RING ligase (CRL) geometry discriminated high from low degradation was therefore unestimable (Table 4B).

**Table 4.** External SAR, CRL Geometry, and OncoAtlas Benchmark and Screen.

| **Module / Stratum** | **Sample / Scope** | **Primary Metric** | **Contrast / Ceiling** | **Boundary & Confounding Disclosure** |
|---|---|---|---|---|
| **Panel A: H3 external SAR ranking (prespecified M ≥ 15 validation incomplete; exploratory negative diagnostic)** |  |  |  |  |
| Reviewed cellular DC50 (100% bivalent PROTAC/IMiD) | 10 series / 189 | Composite ρ = -0.0567 | Δρ = +0.0125 [-0.266, 0.202] | Exact P=0.46875; 11-row q=0.8021 (9-row cellular q=0.84375); 0 monovalent glues |
| Cellular QC pass / with censored limits | 8 (132) / 10 (195) | −0.0567 / −0.1412 | Δρ = -0.1148 / -0.0760 | 9/10 CRBN; 9 excl. series (209 cpds) + 47 intra-series = 256 excl. |
| Direct assays — physics_affinity_composite | 2 series / 46 | CDC34A–Ub: +0.165 (n=30) | FKBP12–FRB: -0.403 (n=16) | 95% CIs [-0.232, +0.536] & [-0.857, +0.172] |
| Direct assays — neg_delta_e_ternary (−ΔE) | 2 series / 46 | CDC34A–Ub: +0.108 (n=30) | FKBP12–FRB: +0.247 (n=16) | 95% CIs [-0.307, +0.502] & [-0.330, +0.748]; distinct single-term metric |
| **Panel B: H4 full-length CRL ubiquitination geometry (primary endpoint unestimable)** |  |  |  |  |
| Original H4 catalog (121 entries: 110 high / 11 low) | 0 eligible negs | Primary AUROC: NA | Coef / LRT P: NA / NA | Raw AUROC 0.4926 (0.4945 excl. 11 fails); CRBN–IKZF2=0; IKZF1 (n=2): 26.6–27.6; IKZF3 (n=30): 23.8–29.4 clashes |
| Post-hoc within-study matched (4 groups, 70 poses) | 14 obs (10 pairs) | 3 wins / 7 ties / 0 losses | Concordance: 0.625 | Omit CDO1-5 → 0/7/0 (0.500); full-length matched CRBN (10 tasks) clashes 215.8–353.6 (poses 47–433) |
| **Panel C: OncoAtlas core benchmark and separate fixed-probe screen** |  |  |  |  |
| Core T3 | 15/48 hits | Atlas AUC 0.5798 | ipTM AUC 0.8101 | FPR 72.73% at Atlas score ≥ 0.50 |
| Non-classical E3 overlap, T1–T3 | 3/23 hits | Atlas AUC 0.4667 | ipTM AUC 0.6000 | Pooled release tiers |
| Non-classical E3 overlap, T3 | 2/15 hits | Atlas AUC 0.1923 | ipTM AUC 0.5000 | T3 subset of the pooled group |
| Fixed probes, score ≥ 0.50 | 13 × 48 pairs | WT 16/26 (61.54%) | Variant 42/91 (46.15%) | Unspecified 281/507 (55.42%) |
| Main panel filtering (540 pairs → dual-check strict) | 280 → 69 → 29 → 5 | Internal 69: 92,753 (22.36%) | Strict 29: 21 VHL, 7 CRBN, 1 DCAF11 | 6-protein union (5-E3 cap 91,275). CRL geometry unavailable for 7/12 proteins (3 failed overlays, 4 excluded). |
| cBioPortal match ceiling (5 strict VHL variants) | 414,865 / 385,845 | 31,833 samples (7.67%) | 29,955 IDs (7.76%) | Audited 552-study cBioPortal snapshot: 179 MSK/IMPACT studies = 68.95% (286,062/414,865); 3/4 KRAS muts < WT (0.6556) |

*Note.* Panel A compares the composite score (physics\_affinity\_composite) and negative ternary potential energy (−ΔE\_ternary) in two non-E3 direct assays. Panel C compares the Atlas score and ipTM on the same Boltz-2 poses for core complexes with their native ligands. A hit requires interface DockQ ≥ 0.23. The overlap group comprises core complexes whose E3 or presenter belongs to a non-classical family represented in the main screen. The separate unlabeled screen uses one fixed probe per protein (Table S6). The 624 tasks include 26 labeled wild type (WT), 91 with an explicit variant and 507 with no variant status specified. The main panel spans 12 proteins and 45 targets. The cBioPortal match ceilings use 552 studies (414,865 samples, 385,845 unique patient IDs), including 179 MSK/IMPACT studies with 286,062 samples (68.95%) and 123 TCGA studies with 44,361 samples (10.69%). Under the 0.75 × van der Waals pre-QC check, internal-pass pairs shift 69→67 while full-union sample coverage remains 92,753 (22.36%, Table S4). Abbreviations: AUC/AUROC, area under the receiver operating characteristic curve; BH, Benjamini–Hochberg; CI, confidence interval; CRBN, cereblon; CRL, cullin-RING E3 ubiquitin ligase; DC50, half-maximal degradation concentration; FPR, false-positive rate; H3/H4, hypotheses 3 and 4; IMiD, immunomodulatory imide drug; ipTM, interface predicted template modeling score; LRT, likelihood-ratio test; MSK, Memorial Sloan Kettering; NA, not applicable; PROTAC, proteolysis-targeting chimera; QC, quality control; SAR, structure–activity relationship; T1–T3, temporal release tiers; TCGA, The Cancer Genome Atlas; VHL, von Hippel–Lindau protein; WT, wild type; ΔE, binding potential energy difference; ρ, Spearman rank correlation coefficient. Differences are computed from unrounded underlying values.

A post-hoc comparison of 14 observations matched within three studies yielded three wins for the higher-degradation compound, seven ties and no losses (Fig. 5 and Table S4A). All three wins depended on a single weak-binding control, CDO1 compound 5. Removing it left seven ties and no evaluable comparisons after QC.

**Figure 5.**
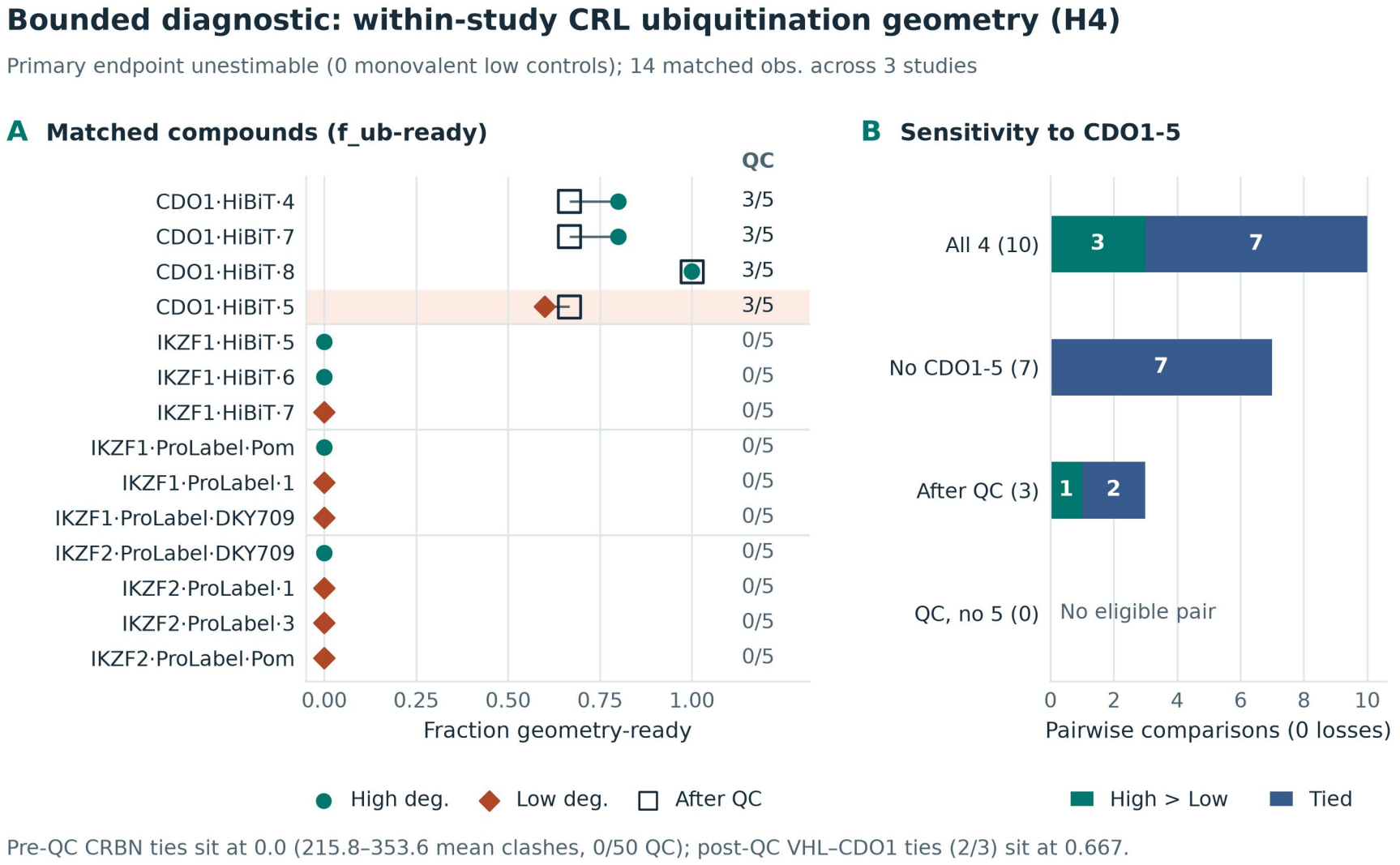
Within-study CRL ubiquitination geometry diagnostic (H4). The matched analysis covers 14 observations across three studies. Panel A shows the fraction of poses meeting the geometry criterion for high-degradation (teal circles) and low-degradation (rust diamonds) compounds. Open squares indicate results after QC. Shading marks the shared control, CDO1 compound 5. Panel B counts wins and ties as eligibility criteria change. Removing compound 5 eliminates all three wins. The two remaining post-QC ties in the full matched set occurred at a fraction of 0.667.

The overlay treated the catalytic E2 and ubiquitin as rigid parts of the CRL4 scaffold. All 50 matched CRBN poses exceeded the five-residue clash limit, and all seven CRBN comparisons tied at zero. Only 12 of 70 poses passed internal QC, all from the VHL–CDO1 series.

#### OncoAtlas interface scores and fixed-probe screening

With each complex’s original ligand, 15 of 48 T3 poses selected by OncoAtlas met the interface threshold. On those same poses, the AUROC for interface recovery was 0.5798 for Atlas, 0.8101 for Boltz-2 ipTM and 0.8343 for the native ranking score. At the 0.50 Atlas threshold, 24 of 33 misses scored positive (Extended Data Fig. 2A and Table 4C).

Among the 23 complexes whose non-classical E3 or presenter also appeared in the screen, three were hits across T1–T3 (Atlas AUROC 0.4667, ipTM 0.6000). The T3 subset had two hits among 15 complexes (0.1923 and 0.5000, respectively). Both comparisons are descriptive.

A separate screen used one fixed probe per protein across 48 targets. It had neither activity labels nor reference poses. The 13 probes included KB02 for DCAF16 (Zhang et al., 2019) and A1CK5 for DCAF11 (Yoon et al., 2026; Modis, 2026). In the exploratory DCAF11–KRAS G12D model, A1CK5 lay 16.76 Å from Asp12. The archived example came from a separate refinement run and passed the chirality check that the batch prediction failed. We excluded human FBXW7 from the main panel because its probe preferentially inhibits yeast Cdc4 (Orlicky et al., 2010). The main analysis covered 540 of the 624 pairs (Table S6A).

Seven of 12 main-panel proteins lacked evaluable CRL geometry. Overlays failed for DCAF1, DCAF2 and DCAF16. CypA, GID4 and TRIM21 were outside the CRL analysis, and KBTBD4 lacked an experimental scaffold.

Of 280 pairs scoring at least 0.50, 69 passed the original internal checks and 67 passed the corrected checks. Both versions yielded 29 pairs after the CRL filter. Requiring explicit amino acid variants left five pairs, all involving VHL. Three of four KRAS variants scored below wild type (Extended Data Fig. 2B–D and Table S4B–C).

The five pairs matched 31,833 of 414,865 cBioPortal samples (7.67%) and 29,955 of 385,845 patient IDs (7.76%). These database counts depend on cohort composition and panel design. MSK/IMPACT studies supplied 68.95% of samples. Adding a symmetric essentiality penalty removed CypA from all 12 sample and patient-ID Pareto optima.

## Discussion and Limitations

The value of a better ranking method depends on what the candidate pool contains. For familiar interfaces, the gap between pool coverage and Top-1 accuracy leaves room for better selection, as seen in earlier benchmarks (Liao, 2026; Liao et al., 2026). For five of the six non-classical, non-covalent glues in the zero-overlap subset, none of the 30 candidates reached the interface threshold. Reranking the same poses could not recover those interfaces.

Confidence also depended on what the model received. Boltz-2 assigned higher confidence to the incorrect two-chain DDB1–CDK12 orientation than to the more accurate predictions with Cyclin K. This result matters for methods that steer sampling with confidence scores (Shen et al., 2025; Linker et al., 2026). The frozen reranker illustrates a separate risk. Its channel indicator rewarded candidates missing the very ligand comparisons the model was designed to use. The screened refit removed that dependence but still performed poorly on T3.

Restrained minimization resolved most clashes but rarely restored the ligand’s position relative to the target. A pose could also pass standard docking checks with an inverted carbon stereocenter, a relevant distinction for enantiomer-specific assemblies such as CRBN–GSPT1 (Park et al., 2026). Interface recovery, ligand placement and stereochemistry therefore warrant separate evaluation. Calculations of dynamics and binding energetics address further questions about stability (Mao et al., 2026; Y. Li et al., 2026; Thaler et al., 2026).

The downstream analyses illustrate why structural accuracy alone cannot establish cellular activity. The cellular series contained only bivalent degraders, whose potency also depends on permeability and ubiquitination kinetics. The primary CRL analysis lacked eligible low-degradation controls and was sensitive to the rigid scaffold definition. OncoAtlas could be evaluated against known interfaces with their original ligands. The fixed-probe screen instead measures how many pairs pass structural filters across a selected panel of proteins and targets.

This benchmark was retrospective. All 288 timestamped T3 holo runs preceded the freeze of the local analysis plan. The study had no public preregistration. An addendum replaced monotone LightGBM with MILP as the primary reranker. The screened refit, input perturbations and matched CRL comparisons were exploratory. Release dates and family composition varied together, and the six complexes without overlap provide limited precision. The input experiments used one Boltz-2 checkpoint and one seed. Their generality across models remains open.

For each complex, reporting whether the pool contains a correct interface, whether the selector finds it and whether that same pose places the ligand correctly makes the limits of reranking explicit.

## Methods

### Benchmark curation, temporal stratification, and modality auditing

Experimental ternary complex coordinates, biological assembly 1 assignments, authoritative initial release dates, and Chemical Component Dictionary definitions were retrieved from the Protein Data Bank via RCSB (Berman et al., 2000; Burley et al., 2023) and parsed with GEMMI (Wojdyr, 2022). Candidate complexes across 15 active E3 ligase and presenter families required a small-molecule ligand of molecular weight ≥ 200 Da forming at least three heavy-atom contacts within 4.5 Å to both designated E3/presenter chains and target chains, yielding 442 raw complexes. Sixty-nine entries released between January 13, 2021 and September 30, 2021 were isolated into a temporal buffer tier separating the Chai-1 and Protenix default cutoffs, leaving 373 structures across T0–T3. Remaining entries were clustered within each E3 family and temporal tier at 30% target sequence identity (all-pairs BLOSUM62 alignment at ≥ 50% coverage with identical-UniProt merge) and 70% ECFP4 Tanimoto chemical similarity using RDKit (version 2026.09.3; Landrum et al., 2026), yielding 194 non-redundant per-tier clusters (170 cross-tier family clusters) whose representatives were chosen strictly by experimental resolution and interface completeness without inspecting predictions. Applying a three-pass stratified 105-complex core quota (curated milestone priority, novel sequence-cluster coverage, and family round-robin balancing; 89 deduplicated clusters outside the 105-complex cap, and 17 same-family ECFP4 ≥ 0.70 pairs across tiers or distinct targets collapsed in two-level cluster averaging or excluded in non-overlap slices) yielded 105 core complexes (Table S5): T0 (17, ≤ January 12, 2021), T1 (9, October 1, 2021 to May 31, 2023), T2 (31, June 1, 2023 to June 30, 2025), and T3 (48, July 9, 2025 to December 9, 2026). Interface structural topology clusters were built via multimeric chain-mapped alignment (-mm 1 –ter 1) at bidirectional minimum TM-score ≥ 0.50 using US-align (Zhang et al., 2022). Primary-literature curation reclassified six core benchmark modalities relative to historical metadata (21KR to engineered assembly, Yue et al., 2026; 8OV6 to intramolecular bivalent glue, Hsia et al., 2024; 8YMB and 9YA9 to bivalent PROTAC, Li et al., 2024; Mortensen et al., 2026; and 9DTW and 9DU1 to monovalent molecular glue, Zandi et al., 2026; Table S6, Panel B), yielding 73 revised core molecular glues and 33 revised T3 molecular glues (23 sequence clusters, 8 families; 11 covalent and 22 non-covalent). An input-screened sensitivity panel (85/105 core; 29/33 T3 glues) excludes 10 cropped DDB1–CDK12 entries, 8 omitted-SEP 14-3-3 entries, 1 omitted-CAS77 entry (29HO), and 1 short construct (7BQV).

### Evaluated co-folding checkpoints, counterfactual arms, and retrospective protocol boundary

Five open-source biomolecular co-folding checkpoints were evaluated on identical chain definitions, ColabFold multiple sequence alignments generated with MMseqs2 (Steinegger & Söding, 2017), and pre-reaction canonical SMILES: Boltz-2 v2.2.1 (structural cutoff June 1, 2023 exclusive, identical to inclusive May 31, 2023 in Table 1 because no benchmark entries were released on June 1, 2023, Passaro et al., 2025), Chai-1 v0.6.1 (cutoff January 12, 2021; Chai Discovery et al., 2024), Protenix v1 default (cutoff September 30, 2021; ByteDance AML AI4Science Team et al., 2025), Protenix v1 20250630 (cutoff June 30, 2025; ByteDance AML AI4Science Team et al., 2025), and OpenFold 3 OpenBind-0 via OpenFold3-preview v0.5.1 (cutoff June 30, 2025; Ahdritz et al., 2024; Nelen et al., 2026; The OpenFold3 Team, 2026). Proprietary AlphaFold 3 (Abramson et al., 2024) was not executed. Each engine generated five full-MSA models per complex (25 full-MSA candidates), supplemented by five Boltz-2 annealed shallow-MSA models (16-sequence MSA annealing) to form a 30-candidate pool per complex (3,150 core candidates; 1,440 T3 candidates).

The full-MSA benchmark comprised 666 tasks. Each complex contributed a native-ligand (holo) task, a ligand-free (apo) task, three decoy tasks and one cross-family ligand swap. We also included stereoisomer controls for 36 complexes, inverting one or two stereocenters. These controls have no assumed activity label. Fourteen of 26 T0/T1 training complexes used one of 11 T3 ligands as a swap donor.

The filtered pool contained 16,064 records from ChEMBL 37 (Zdrazil et al., 2024), PubChem (Kim et al., 2025), PROTAC-DB 4.0 (Ge et al., 2026) and AutoTPDplus (Rao et al., 2026). We excluded matches to the specified E3-anchor substructures. Absolute differences from the native ligand could be at most 20 Da in molecular weight, 0.5 in cLogP, one donor, one acceptor and two rotatable bonds. Tanimoto similarity on 2,048-bit radius-2 Morgan fingerprints had to be below 0.25 to the native ligand and below 0.40 between assigned decoys for the same complex. We retained up to 120 candidates per complex by increasing match cost. The cost was the sum of the absolute mass difference divided by 20, twice the absolute cLogP difference, half the sum of the three absolute count differences and the Tanimoto similarity to the native ligand. Gurobi minimized total cost subject to three decoys per complex and no reuse (Gurobi Optimization, LLC, 2026). The 315 assigned records came from ChEMBL (170), PubChem (88) and PROTAC-DB (57). The replication package identifies the exact solution used for prediction because different assignments can share the same minimum cost.

Across 48 T3 complexes, all 288 holo runs with individual timestamps finished 13.87–27.65 hours before the local analysis plan was frozen. The 259 non-holo tasks accounted for 1,295 additional runs across five checkpoints. The timestamp log covers only the holo runs. The study was retrospective and all analyses were exploratory.

### Interface scoring, official DockQ v2.1.3 verification, and reranker formulations

Induced-interface DockQ (Basu & Wallner, 2016; Mirabello & Wallner, 2024) was computed strictly between designated E3/presenter and target chains, excluding constitutive adaptors (such as DDB1 in CRBN/DCAF complexes or Elongin B/C in VHL), with binary interface success defined as DockQ ≥ 0.23. Matched-coordinate rescoring aligned experimental reference coordinates to exact modeled polymer residues and chain-internal modifications across 3,219 stored predictions in 19 affected complexes (6 threshold crossings, 2 holo), correcting an earlier coordinate-parser filter that stripped intra-chain HETATM modified residues. Because our primary DockQ implementation fixes the E3 chain as superposition receptor for LRMSD calculation whereas official DockQ v2 superposes the longer chain (affecting 25/105 core complexes, 14/48 T3, and 8/33 T3 glues including 7 CypA–RAS complexes and strongly asymmetric 9DTW [FKBP12 107 aa versus QDPR 235 aa]), we re-scored all 3,150 core candidates using official DockQ v2.1.3 (zero errors) and report both conventions side by side in Tables 1 and 2.

For each complex and checkpoint, we compared the full-MSA Top-1 holo pose with the Top-1 apo pose and the three Top-1 decoy poses. We used arithmetic means across the three decoys for DockQ, ipTM and the interface backbone displacement from the holo pose. The ligand causal sensitivity index (LCSI) and ΔipTM were the holo values of DockQ and ipTM minus their respective decoy means. We averaged the swap controls within each complex and checkpoint.

A prior-collapse false positive (PCFP) required holo ipTM ≥ 0.60, holo DockQ < 0.23 and at least one of three conditions. The apo displacement was < 2.0 Å, the mean decoy displacement was < 2.0 Å or ΔipTM was < 0.05. A prior-memorization true positive (PMTP) required holo DockQ ≥ 0.23, apo or mean decoy DockQ ≥ 0.23, LCSI < 0.10 and mean decoy displacement < 2.0 Å. Genuine ligand-induced success (GLIS) required holo DockQ ≥ 0.23, LCSI ≥ 0.15 and ΔipTM > 0.05.

All three decoys were scored for 507 of 525 comparisons. For missing decoy poses we assigned zero DockQ in the three-decoy mean and left the three-decoy confidence and displacement means undefined. Three PCFP and nine GLIS classifications remained unresolved. In the primary analysis we counted 25 PCFP, 73 PMTP and 56 GLIS cases. Replacing four failed decoy tasks in a sensitivity analysis gave 26, 74 and 60 cases, respectively.

Candidate reranking compared all five base engines (default and ipTM) against frozen DeBiasGlue-MILP, the apo-only counterfactual ablation, DeBiasGlue-ZeroShot, pairwise monotone LightGBM (Ke et al., 2017), and a four-feature multi-engine pooling ablation (which converged to all-zero weights under L1 penalty 0.2). Gurobi Optimizer (Gurobi Optimization, LLC, 2026) was used strictly for MILP weight fitting and decoy assignment; OncoAtlas panel portfolios were enumerated directly without Gurobi. A post-hoc clean screened refit was trained via Gurobi (MIP gap 0.0) on 21 screened T0/T1 complexes (525 full-MSA candidates; 3,091 ordered pairs across 19 informative complexes and 13 sequence clusters; 6-fold LOFO cross-validation excluding cross-family shared target BRD4 across training folds), omitting annealed shallow-MSA, decoy features, and cross-tier swap donors.

### Input restoration, Cyclin K causal ablation, OpenMM refinement, ligand RMSD, and corrected QC

In the 19-complex post-hoc input-restoration test, Boltz-2 v2.2.1 full MSA (seed 42, 3 recycles, 200 diffusion steps, affinity head disabled) was re-run after restoring full observed polymer segments and chain-internal modifications (SEP, CSO, TPO, CAS) and scored against a unified full-polymer reference (Table S1, Panel A). To isolate obligate Cyclin K omission on the 10 DDB1–CDK12 complexes from zero-MSA gap-filling and ΔBPB stitching, we ran a controlled 2×10 Boltz-2 full-MSA causal ablation with identical sampling settings, restoring full deep MSAs on all chains (DDB1ΔBPB 3,098 sequences with native recombinant IGGNGNSGEI linker, CDK12 3,218 sequences with TPO893, and Cyclin K 3,638 sequences) and comparing clean two-chain (DDB1–CDK12, 1,184 aa) against complete three-chain (DDB1–CDK12–Cyclin K, 1,455 aa) complexes (Table S1, Panel B).

For Stage III physical refinement, 840 preselected poses (8 per complex: 6 channel Top-1 poses plus 2 counterfactual bridging picks) underwent restrained energy minimization in OpenMM 8 (Eastman et al., 2024) using Amber ff14SB for proteins (Maier et al., 2015), OpenFF 2.2.0 Sage for small molecules (openff-2.2.0.offxml; Boothroyd et al., 2023; McIsaac et al., 2024), and GBn2 generalized Born implicit solvent (Nguyen et al., 2013) under 5.0 kcal/mol/Å² protein backbone restraints. We checked vacuum inclusion–exclusion residuals for fixed-pose energies across seven subsystems using a tolerance of 10⁻⁴ kcal/mol. Two retry records exceeded this tolerance (8G46, 1.752 kcal/mol and 9XZG, 0.372 kcal/mol). Dual-end symmetry-aware heavy-atom ligand RMSD was evaluated using RDKit (Landrum et al., 2026) after superposing E3 backbone atoms within 8.0 Å of the experimental ligand, applying one global graph-isomorphism atom permutation across the entire ligand before partitioning heavy atoms into anchor, bridge, and target-facing subsets (within 4.5 Å of experimental target chains). For 21AX, biological assembly 1 established eligibility. We scored both DockQ and ligand placement on deposited chains B (CypA) and A (KRAS). Of 74 ligand heavy atoms, 44 lay within 4.5 Å of KRAS. We stratified the 747 complete-reference pairs by their starting geometry. There were 482 interface misses and 265 hits, of which 189 had target-facing RMSD < 2.0 Å and 76 had RMSD ≥ 2.0 Å. Across the nine incomplete-ligand complexes (72 completed pairs), observed-atom sensitivity restricted mapping to mutually observed heavy atoms, incorporating a full-CCD atom-name correction on 8BU1/RQL (max shift 0.01325 Å; 152 complete-reference controls verified to < 5×10⁻¹⁴ Å). On 36JQ model 4 (pentavalent carbon at atom 37), an exact element-preserving minimum-cost linear-assignment lower bound (2.51119 Å) was computed independently via GEMMI and SciPy over 46 experimental target-facing atoms against all 75 predicted heavy atoms. The internal PanGlue checks covered 5,755 stored conformations. For nonbonded heavy atoms at graph distance ≥ 4, the clash cutoff was the larger of 1.5 Å and 0.75 times the sum of the van der Waals radii. We checked carbon stereocenters and exempted neutral trivalent nitrogens. For the frozen reranker’s 48 T3 selections, we also ran PoseBusters 0.6.5 in dock mode before and after refinement (Buttenschoen et al., 2024). An input error prevented the pre-refinement check for 9NSN and failed refinement left no post-refinement pose.

## Downstream diagnostic protocols

External SAR records were curated from PROTAC-DB 4.0 (Ge et al., 2026), AutoTPDplus (Rao et al., 2026), and primary reports and patent disclosures (citing MolGlueDB, X. Wang et al., 2026, as landscape context without automated scraping), deduplicated to 491 canonical compounds across 21 raw series (527 rows). Assay, construct, and cell-line auditing excluded 9 whole series (209 compounds) plus 47 within-series entries (256 excluded overall), leaving 10 reviewed cellular bivalent series (189 compounds: Wang et al., 2024; Thomas et al., 2023; Acharyya et al., 2024; Weiss et al., 2024; Su et al., 2019; D. Zhou et al., 2023; Zhang et al., 2024; Qiao et al., 2024; Peng et al., 2024; Zhou et al., 2024) and 2 separate direct biophysical stabilization series (46 compounds: St-Cyr et al., 2021; Deutscher et al., 2025). Cellular series were ranked by an equal-weight z-score composite of negative Boltz-2 affinity and negative OpenMM cooperativity energy using within-series Spearman ρ against pDC50 or pEC50; direct biophysical series report both the primary composite and single-term negative ternary potential energy side by side.

Full-length CRL ubiquitination geometry (H4) overlaid Boltz-2 ternary poses onto crystal and cryo-EM CRL scaffolds (including the 3.25 Å cryo-EM CRL4–CRBN–IKZF3–UbcH5a–Ub structure 9V09, released August 19, 2026, and the VHL scaffold 8R5H), requiring scaffold overlay RMSD < 3.0 Å, ≤ 5 heavy-atom clashing residues against designated scaffold body chains, and at least one solvent-accessible target lysine (FreeSASA > 25 Å²; Mitternacht, 2016) within 15–45 Å of the E2∼Ub catalytic center. After auditing all 121 catalog entries (13 H4 modality corrections; zero eligible monovalent low-degradation controls; sole direct-ternary comparator bivalent VHL–SOS1 ZZ151, Z. Zhou et al., 2023), 14 post-hoc within-study matched observations (70 poses) were analyzed across three studies (Tutter et al., 2025; Nishiguchi et al., 2024; Bonazzi et al., 2023; excluding ligand-correction tasks such as Wang et al., 2023).

For structural calibration, we selected the highest Atlas-scoring pose among five full-MSA Boltz-2 predictions for each of the 105 core complexes with its original ligand. We computed AUROC for interface recovery (matched-coordinate DockQ ≥ 0.23) using the Atlas score, ipTM and native ranking score on the selected poses. The non-classical overlap group included core complexes whose E3 or presenter was classified as non-classical in the main Atlas panel. We report the pooled group across release tiers and its T3 subset separately.

In the fixed-probe screen, each of 13 E3 or presenter proteins was paired with the same anchor probe across all 48 targets (Table S6). The Atlas score combined transformed ΔipAE, ΔipTM, bridging and affinity terms with weights of 0.40, 0.25, 0.20 and 0.15, respectively. Non-bridging poses and poses missing ΔipAE received zero. Failing the sandwich geometry check halved the score. We applied the score threshold of 0.50 and the structural filters to the 540 main-panel pairs. Expression and CRISPR essentiality proxy costs integrated Human Protein Atlas (Uhlén et al., 2015), DepMap (Tsherniak et al., 2017), E3Atlas (Liu et al., 2023), and OpenTargets Platform (Buniello et al., 2025). Combinatorial E3-panel portfolios (up to five E3s) and unconstrained full-set unions across all passing proteins were matched against a public de-identified cBioPortal somatic-mutation snapshot (Cerami et al., 2012; de Bruijn et al., 2023; covering 552 studies, 414,865 tumor samples, and 385,845 unique patient IDs, comprising 179 MSK/IMPACT studies [286,062 samples, 68.95%] and 123 TCGA studies [44,361 samples, 10.69%]).

### Hierarchical aggregation and finite-sample statistical inference

To prevent large canonical families and redundant target homologs from dominating summary rates, primary structural success metrics use a two-level hierarchical family macro-average: binary outcomes are averaged within each 30% target sequence cluster inside each E3 family, averaged across clusters within each family, and averaged equally across families. Non-parametric 95% confidence intervals use 10,000 two-level family-and-cluster stratified bootstrap resamples (fixed deterministic seed derived from the 2026-12-23 date stamp, offset +1 for reference strata). Binary reranker comparisons on T3 glues use exact one-sided paired McNemar tests (McNemar, 1947) on both one metadata-selected representative per cluster across 23 clusters and all 33 complexes, alongside centered two-level cluster-bootstrap P-values (improvement, two-sided, and degradation) and 10-bin Platt expected calibration error. We used two-sided Wilcoxon signed-rank tests for H1 contrasts at the complex and cluster-mean levels and for paired Cyclin K contrasts across ten complexes. For OpenMM we tested the two directions separately using one-sided signed-rank tests on complex means. We used two-sided Fisher exact tests for refinement failure. For the ten cellular SAR series, we held the chosen baseline fixed and enumerated all 1,024 ways to exchange the two methods’ correlations within series. The statistic was the difference between their median correlations. We also shuffled activity labels 200 times within each series. We report Benjamini–Hochberg q-values for the comparison families identified in the tables (Benjamini & Hochberg, 1995). For external SAR we show adjustments across all 11 comparisons and separately across the nine cellular comparisons. The replication ledger lists 43 selected exploratory tests. The accompanying tables report additional stratified and sensitivity analyses.

## Data and Code Availability

All benchmark structural coordinates are publicly accessible from the RCSB Protein Data Bank by four-character accession ID (complete 105-complex catalog in Table S5). The external SAR review file (series_review.csv) identifies the publications and patent sources for all 21 candidate series from PROTAC-DB 4.0 and AutoTPDplus. Table S3 lists the ten retained cellular series. Table S6 lists the 13 fixed OncoAtlas probes and six core modality reclassifications. The replication package includes the source and row index for each assigned decoy, the assignment costs and the pairwise exclusions. Public somatic alteration counts derive from cBioPortal, and expression and dependency annotations derive from Human Protein Atlas, DepMap, E3Atlas, and OpenTargets Platform. Self-contained deterministic Python aggregation, exhibit-generation, and Word manuscript assembly scripts, machine-readable result anchors, 3,150 DockQ v2.1.3 scores, 5,755 internal QC records, 96 PoseBusters status records, and 2×10 Cyclin K ablation datasets, the 100-entry BibTeX bibliography, and replication instructions will be released on GitHub and archived on Zenodo upon preprint posting. The release will exclude raw third-party genomic files and proprietary solver license keys.

## Ethics and Human Data Statement

This study consists solely of computational structural benchmarking and secondary aggregate analysis of publicly available macromolecular coordinates, published biochemical and cellular assay values, and publicly accessible de-identified somatic mutation summaries from cBioPortal. No new human participants, identifiable patient records, biospecimens, or animal experiments were collected or generated; institutional review board oversight and informed consent were therefore not required. All OncoAtlas cBioPortal counts represent computational database record-matching ceilings over overlapping public studies and do not constitute clinical evidence, epidemiological prevalence estimates, or therapeutic recommendations.

## Author Contributions, Competing Interests, and Funding

### Author Contributions

Shuai Wu conceived the study, developed the methods and software, curated and analyzed the data, prepared the figures, and wrote the first draft. Zhijun Wang verified the results, reviewed the manuscript, and revised the text. Both authors approved the final manuscript and agreed to its submission.

### Funding

The authors received no direct funding for this study. External support was limited to computing resources.

## Acknowledgments

We thank University of Colorado Boulder Research Computing for access to the Alpine high-performance computing system (https://doi.org/10.25811/k3w6-pk81). The University of Colorado Boulder, the University of Colorado Anschutz, and Colorado State University jointly fund Alpine, with support from the U.S. National Science Foundation through grants OAC-2201538 and OAC-2322260.

## AI-Use Disclosure

The authors used Google Antigravity AI Assistant with Google Gemini for literature screening, drafting, editing, analysis code and exhibit preparation. They also used OpenAI Codex to check numerical results and references, revise the analysis and verification scripts, and edit the text, figures and tables. The authors take responsibility for the manuscript and the analyses.

## Extended Data and Supplementary Exhibits

**Extended Data Figure 1.**
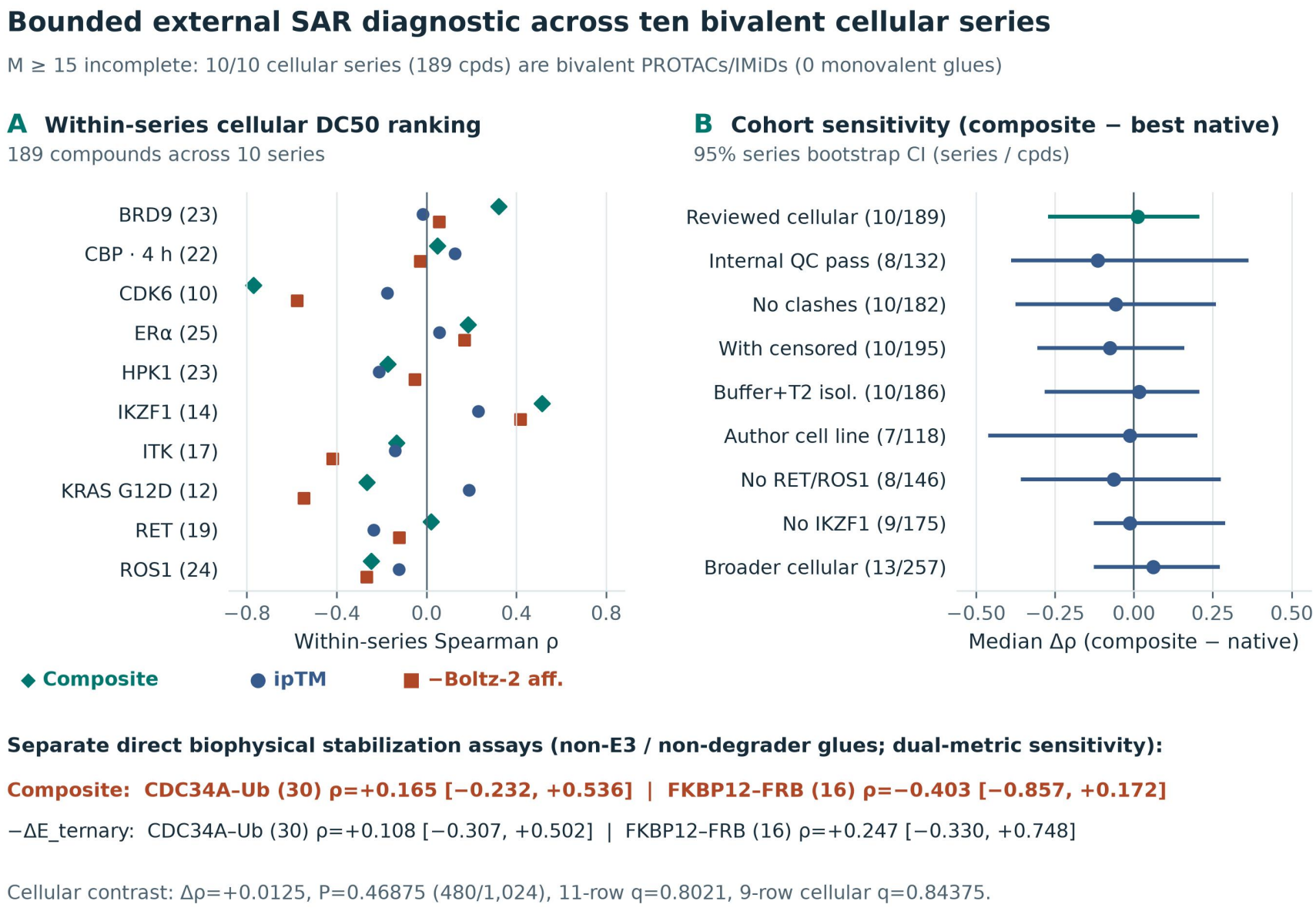
External SAR diagnostic across ten bivalent cellular series. The ten series contain 189 compounds. Panel A shows Spearman correlations with cellular activity for the exploratory composite (teal diamonds), ipTM (blue circles) and negative Boltz-2 affinity (rust squares). Panel B compares the composite with the best native baseline across nine analyses. Intervals are 95% series bootstrap intervals. For the reviewed cellular set, the exact sign-flip P was 0.46875. Adjusted q values were 0.8021 across 11 tests and 0.84375 across nine cellular tests.

**Extended Data Figure 2.**
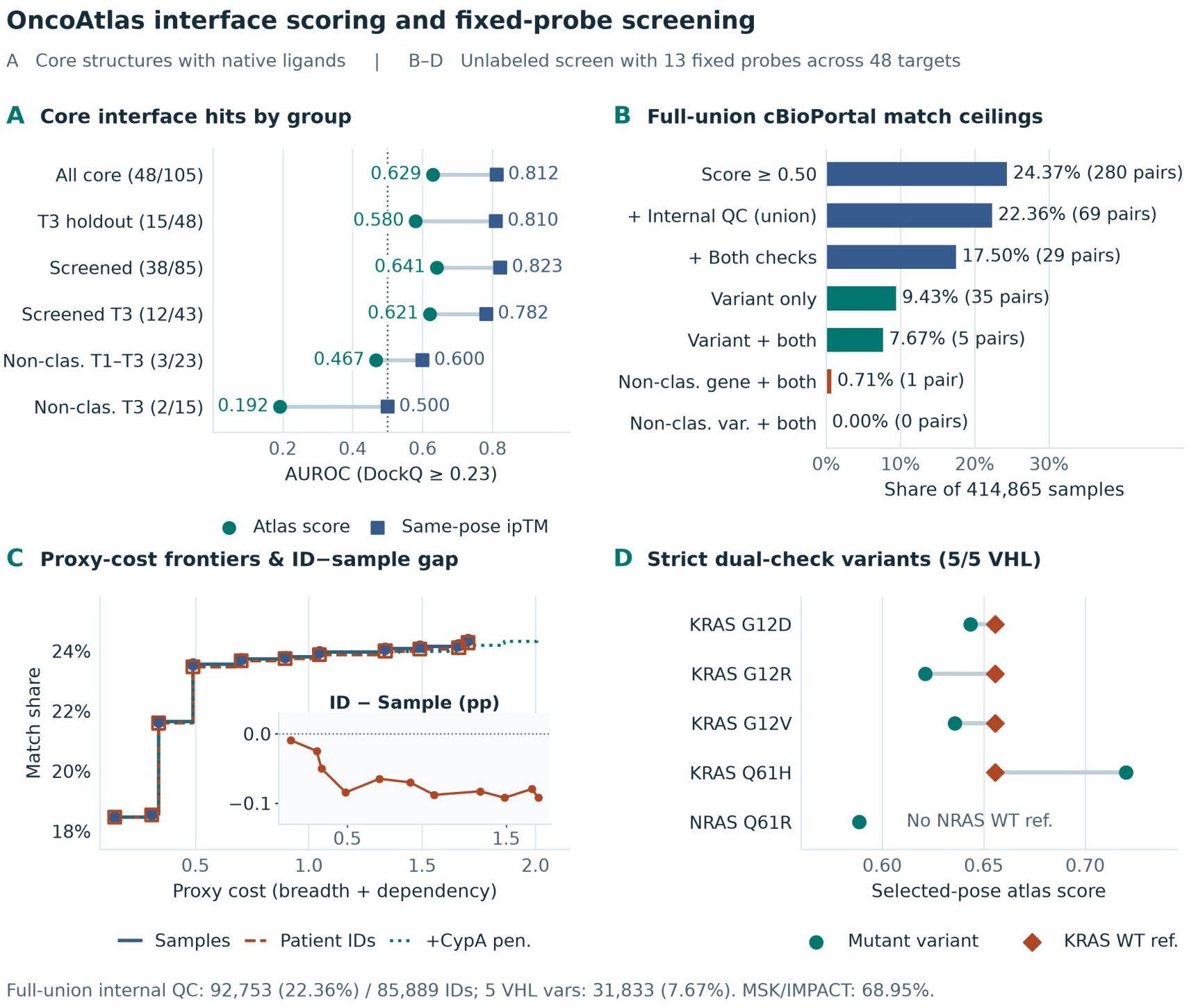
OncoAtlas interface discrimination on core complexes and filtering of fixed-probe pairs. Panel A compares Atlas (teal circles) and ipTM (blue squares) on the same poses with original ligands. Labels give interface hits and sample sizes. The non-classical overlap group spans T1–T3. Panels B–D refer to the separate unlabeled fixed-probe screen. Panel B shows the fraction of 414,865 cBioPortal samples matching at least one retained pair. The original internal check retained 69 pairs and the corrected check retained 67, with identical sample counts. Panel C shows the trade-off between proxy cost and sample or patient-ID matches, including the effect of penalizing CypA essentiality. Panel D compares explicit variants with VHL–KRAS wild type. NRAS lacks a wild-type reference.

**Supplementary Figure S1.**
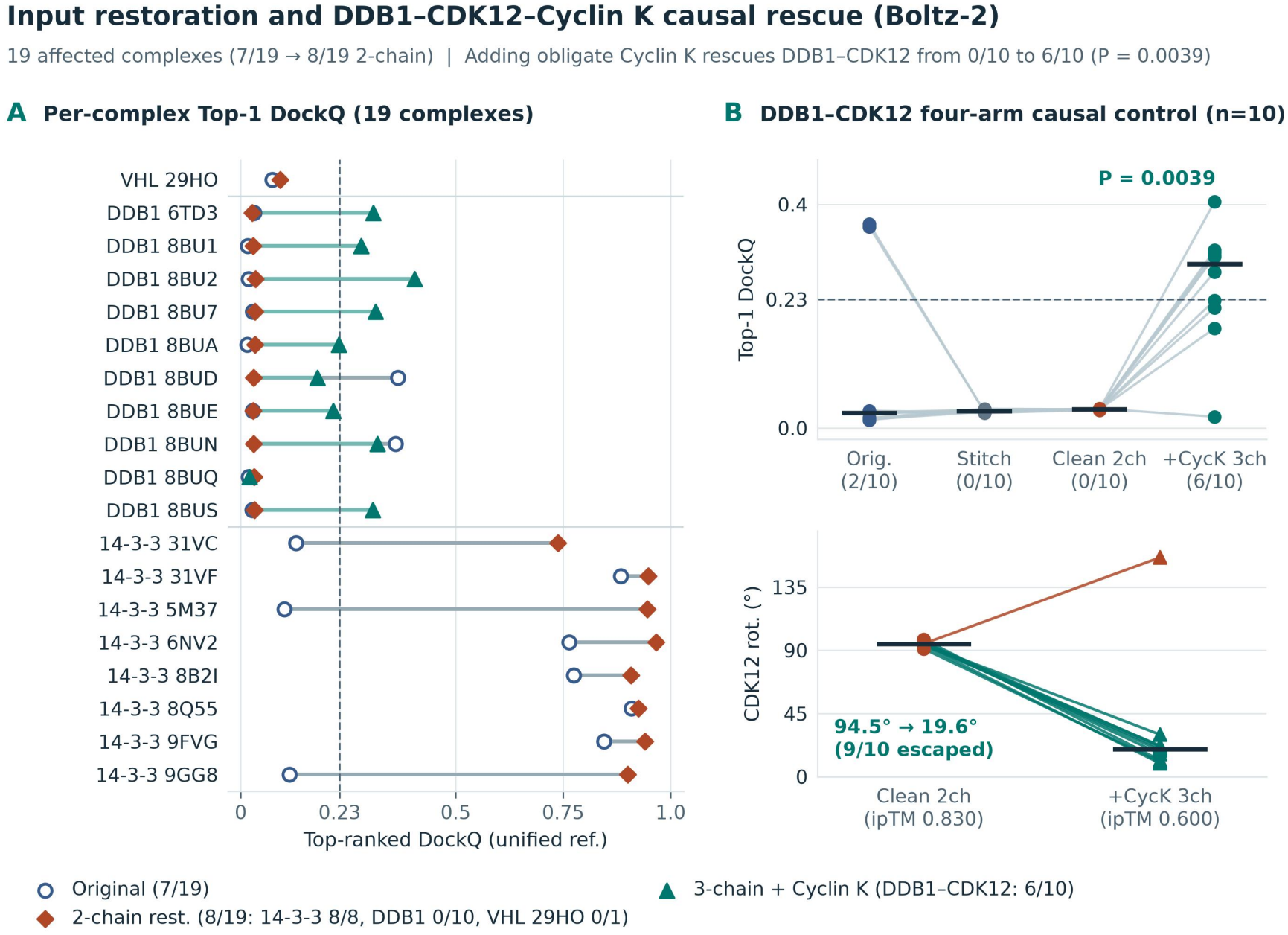
Input restoration and DDB1–CDK12–Cyclin K causal rescue in Boltz-2. Panel A compares Top-1 DockQ for original inputs (blue circles), restored two-chain inputs (rust diamonds) and inputs with Cyclin K (teal triangles). The dashed line marks DockQ = 0.23. Panel B shows Top-1 DockQ and CDK12 rotation for ten complexes under four input conditions. The final two conditions share full MSAs and the native recombinant linker and differ only in the inclusion of Cyclin K.

**Supplementary Figure S2.**
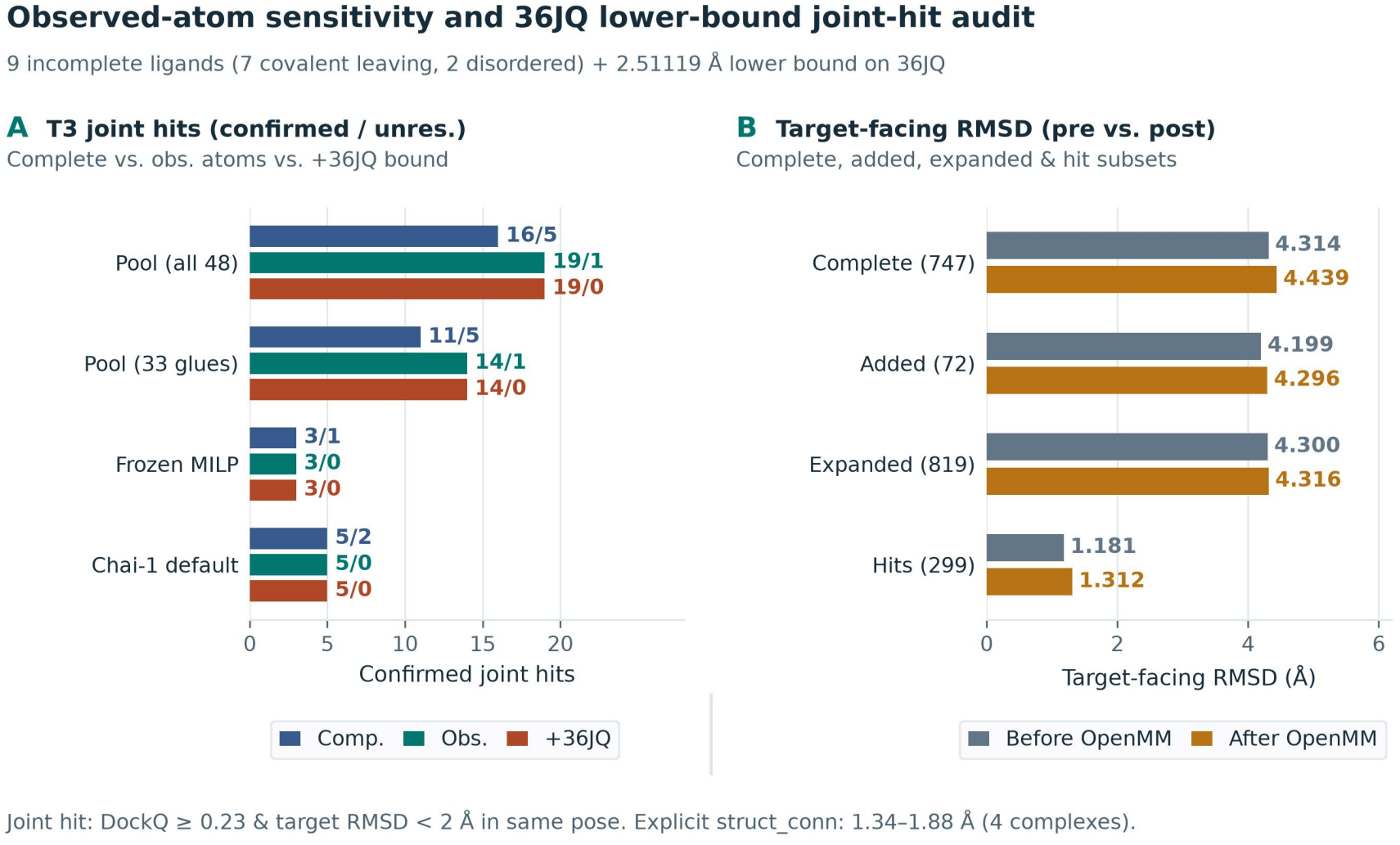
Observed-atom sensitivity and 36JQ lower-bound joint-hit audit. Panel A tracks confirmed and unresolved joint hits using complete references, observed atoms and the 2.51119 Å lower bound for 36JQ model 4. The final counts are 19/48 for the full T3 pool and 14/33 for glues, including the partial reference for 9NFR. Panel B shows median target-facing ligand RMSD before (slate) and after (amber) refinement. Adding 72 pairs with incomplete ligand references expands the analysis from 747 to 819 pairs.

**Table S1.** Per-Complex Boltz-2 Input-Restoration Results (N = 19) and DDB1–CDK12–Cyclin K Four-Arm Causal Control (N = 10)

| **PDB** | **Group** | **Native E3/Tgt** | **Length (aa)** | **Restored Mods (Std A/B)** | **Orig. DockQ** | **Rest. DockQ** | **Delta** | **5-Pose Max** |
|---|---|---|---|---|---|---|---|---|
| **Panel A: Unified full-polymer restoration across all 19 affected complexes (Boltz-2 v2.2.1)** |  |  |  |  |  |  |  |  |
| 29HO | VHL | V/D | 268 → 269 | A:CAS77 | 0.073 | 0.091 | +0.018 | 0.120 → 0.125 |
| 6TD3 | DDB1–CDK12 | A/B | 900 → 1159 | B:TPO893 | 0.031 | 0.027 | -0.004 | 0.034 → 0.032 |
| 8BU1 | DDB1–CDK12 | A/B | 900 → 1156 | B:TPO893 | 0.016 | 0.029 | +0.014 | 0.027 → 0.031 |
| 8BU2 | DDB1–CDK12 | A/B | 900 → 1153 | B:TPO893 | 0.018 | 0.035 | +0.016 | 0.029 → 0.035 |
| 8BU7 | DDB1–CDK12 | A/B | 900 → 1155 | B:TPO893 | 0.028 | 0.033 | +0.004 | 0.029 → 0.033 |
| 8BUA | DDB1–CDK12 | A/B | 900 → 1151 | B:TPO893 | 0.015 | 0.034 | +0.019 | 0.021 → 0.034 |
| 8BUD | DDB1–CDK12 | A/B | 900 → 1155 | B:TPO893 | 0.365 | 0.030 | -0.335 | 0.365 → 0.033 |
| 8BUE | DDB1–CDK12 | A/B | 900 → 1155 | B:TPO893 | 0.027 | 0.029 | +0.001 | 0.292 → 0.032 |
| 8BUN | DDB1–CDK12 | A/B | 900 → 1153 | B:TPO893 | 0.360 | 0.030 | -0.330 | 0.360 → 0.033 |
| 8BUQ | DDB1–CDK12 | A/B | 900 → 1143 | B:TPO893 | 0.018 | 0.031 | +0.013 | 0.030 → 0.031 |
| 8BUS | DDB1–CDK12 | D/E | 900 → 1155 | B:TPO893 | 0.026 | 0.032 | +0.005 | 0.040 → 0.033 |
| 31VC | 14-3-3 | A/P | 245 → 245 | B:SEP218 | 0.128 | 0.738 | +0.610 | 0.131 → 0.757 |
| 31VF | 14-3-3 | A/P | 243 → 243 | B:SEP29 | 0.884 | 0.948 | +0.064 | 0.923 → 0.948 |
| 5M37 | 14-3-3 | B/C | 245 → 245 | B:SEP216 | 0.101 | 0.945 | +0.844 | 0.140 → 0.945 |
| 6NV2 | 14-3-3 | A/P | 245 → 245 | A:CSO38 B:SEP127 | 0.763 | 0.966 | +0.203 | 0.763 → 0.971 |
| 8B2I | 14-3-3 | A/B | 244 → 244 | B:SEP179 | 0.775 | 0.908 | +0.133 | 0.812 → 0.947 |
| 8Q55 | 14-3-3 | A/P | 244 → 244 | B:SEP259 | 0.909 | 0.926 | +0.017 | 0.920 → 0.926 |
| 9FVG | 14-3-3 | A/P | 239 → 239 | B:SEP214 | 0.845 | 0.940 | +0.095 | 0.870 → 0.940 |
| 9GG8 | 14-3-3 | A/P | 245 → 245 | B:SEP214 | 0.113 | 0.900 | +0.787 | 0.561 → 0.915 |
| **Panel B: DDB1–CDK12–Cyclin K four-arm causal control on 10 complexes (Boltz-2 v2.2.1, identical seed & full MSAs)** |  |  |  |  |  |  |  |  |
| **PDB** | **Ligand** | **Orig. 2ch** | **Stitch 2ch** | **Clean 2ch (No CycK)** | **3ch + Cyclin K** | **Rot. (2ch→3ch)** | **ipTM_AB (2ch→3ch)** | **CycK DockQ / ΔTop-1** |
| 6TD3 | RC8 | 0.031 | 0.027 | 0.033 | 0.308 | 91.1° → 10.6° | 0.803 → 0.598 | 0.681 (+0.275) |
| 8BU1 | RQL | 0.016 | 0.029 | 0.034 | 0.280 | 93.8° → 20.4° | 0.686 → 0.650 | 0.753 (+0.246) |
| 8BU2 | RVQ | 0.018 | 0.035 | 0.034 | 0.405 | 95.4° → 16.2° | 0.797 → 0.694 | 0.781 (+0.371) |
| 8BU7 | RS5 | 0.028 | 0.033 | 0.034 | 0.314 | 93.3° → 9.5° | 0.850 → 0.588 | 0.645 (+0.280) |
| 8BUA | RVH | 0.015 | 0.034 | 0.034 | 0.229 | 94.4° → 22.0° | 0.846 → 0.576 | 0.690 (+0.194) |
| 8BUD | RP9 | 0.365 | 0.030 | 0.034 | 0.178 | 94.2° → 30.0° | 0.833 → 0.602 | 0.744 (+0.145) |
| 8BUE | RVU | 0.027 | 0.029 | 0.034 | 0.215 | 95.7° → 21.7° | 0.786 → 0.517 | 0.648 (+0.181) |
| 8BUN | RNF | 0.360 | 0.030 | 0.033 | 0.318 | 94.8° → 18.7° | 0.832 → 0.643 | 0.775 (+0.285) |
| 8BUQ | RQ9 | 0.018 | 0.031 | 0.035 | 0.020 | 94.7° → 156.1° | 0.848 → 0.679 | 0.779 (-0.015) |
| 8BUS | RMX | 0.026 | 0.032 | 0.032 | 0.307 | 97.8° → 11.8° | 0.828 → 0.586 | 0.678 (+0.275) |

*Note.* Boltz-2 v2.2.1 full MSA (seed 42, 3 recycles, 200 diffusion steps, no affinity head). Panel A: Chain identifiers A and B in 'Restored Mods' denote standardized renumbered chains (A = E3/presenter, B = target); native PDB chain IDs are listed in 'Native E3/Tgt' (29HO native V:CAS77, 14-3-3 phosphopeptides on native chains P, C, or B, and 8BUS native chains D/E). Panel B causally decouples Cyclin K omission from zero-MSA gap-fill and ΔBPB stitching across all 10 DDB1–CDK12 complexes using deep full MSAs (Cyclin K 3,638 seqs, CDK12 3,218 seqs, DDB1ΔBPB 3,098 seqs with native IGGNGNSGEI linker and TPO893): clean 2-chain without Cyclin K remains 0/10 hits (median DockQ 0.0337, rotation 94.5°, shift 14.65 Å, hallucinated ipTM\_AB 0.830), whereas adding obligate 271-aa Cyclin K lifts hits to 6/10 (median DockQ 0.2932, paired Wilcoxon P = 0.0039; Max-5 10/10 improved, P = 0.00195; rotation drops to 19.6° with 9/10 escaping the false attractor; CDK12–Cyclin K heterodimer DockQ 0.717; ipTM\_AB calibrates to 0.600). All 10 complexes have len(DDB1) > len(CDK12), making fixed-E3 and official DockQ v2 identical. Abbreviations: aa, amino acids; CAS77, S-(dimethylarsenic)cysteine; CDK12, cyclin-dependent kinase 12; CSO, S-hydroxycysteine; CycK, Cyclin K; DDB1, DNA damage-binding protein 1; DockQ, docking quality score; ipTM\_AB, DDB1–CDK12 interface predicted template modeling score; MSA, multiple sequence alignment; PDB, Protein Data Bank; Rot., CDK12 rigid-body rotation relative to crystal reference; SEP, phosphoserine; Std, standardized; Tgt, target; TPO, phosphothreonine; VHL, von Hippel–Lindau protein. Differences are computed from unrounded underlying values.

**Table S2.** Chemical-State and Crystallographic Audit of the Nine Incomplete-Ligand Core Complexes.

| **PDB** | **CCD (Copy)** | **Obs./Total** | **Missing Atom(s)** | **Target Atoms (Full / Input)** | **Verified Mechanism & Sensitivity** |
|---|---|---|---|---|---|
| 31VC | WPN (A:302) | 21/22 | CL1 | 10 / 10 | Covalent leaving atom (no struct_conn; Cys38 SG–C2 2.55–2.64 Å) |
| 31VF | WQN (A:303) | 22/23 | CL1 | 7 / 7 | Covalent leaving atom (explicit struct_conn Cys38 SG–C2 1.881 Å) |
| 36MP | A1DKJ (B:501) | 22/23 | F1 | 6 / 6 | Covalent leaving atom (explicit struct_conn His353 NE2–S02 1.706 Å) |
| 8B2I | OQ9 (A:305) | 14/15 | O2 | 12 / 12 | Covalent leaving atom (no struct_conn; Lys122 NZ–C9 1.427 Å, Cys180 SG–S1 2.020 Å) |
| 8BU1 | RQL (B:1101) | 31/34 | C20, N8, N9 | 29 / 21 | Crystallographic disorder (RQL 27↔31 CCD fix, max Δ 0.01325 Å; full 29 vs cropped 21 target atoms) |
| 8Q55 | JOL (A:305) | 21/22 | CL1 | 8 / 8 | Covalent leaving atom (explicit struct_conn Cys38 1.829 Å & Lys122 1.354 Å) |
| 9C5V | A1AUO (A:501) | 60/61 | CL1 | 28 / 28 | Covalent leaving atom (no struct_conn; Cys141 SG–C47 1.502 Å) |
| 9GG8 | TW8 (A:301) | 20/21 | O1 | 12 / 12 | Covalent leaving atom (explicit struct_conn Lys122 NZ–C02 1.344 Å) |
| 9NFR | A1BYX (B:502) | 21/29 | C1, C2, C22, C3, C4, N2, N3, O3 | 10 / 10 | Crystallographic disorder (8/29 heavy atoms unobserved; sensitive if missing ≥2.52–2.95 Å) |

*Note.* Seven of nine incomplete-ligand core complexes reflect covalent leaving atoms eliminated upon adduct formation rather than crystallographic disorder; only 8BU1 and 9NFR reflect missing electron density. Explicit mmCIF struct\_conn covalent bond records occur in exactly 4 complexes (31VF, 36MP, 8Q55, 9GG8) spanning 1.34–1.88 Å (1.344–1.881 Å exact); 31VC, 8B2I (including Cys180–S1 2.020 Å), and 9C5V have no explicit struct\_conn record. Target Atoms lists full-polymer / cropped-input counts (differing only for 8BU1: 29 full vs. 21 cropped). Separately, complete-ligand 36JQ (A1DJQ, 75/75 atoms) model 4 has a predicted pentavalent carbon excluded via an exact 2.51119 Å element-preserving linear-assignment lower bound. Abbreviations: CCD, Chemical Component Dictionary; mmCIF, macromolecular Crystallographic Information File; Obs., observed; PDB, Protein Data Bank; struct\_conn, mmCIF covalent/special connection record. Differences are computed from unrounded underlying values.

**Table S3.** Per-Series Audit and Within-Series Spearman Correlations for the Ten Reviewed External Cellular Series.

| **Target Series** | **E3** | **Architecture** | **N** | **Span (log10)** | **Composite ρ** | **ipTM ρ** | **−Aff. ρ** | **Source DOI** |
|---|---|---|---|---|---|---|---|---|
| BRD9 | CRBN | bifunctional | 23 | 2.92 | +0.322 | -0.017 | +0.056 | 10.1021/acs.jmedchem.4c00971 |
| CBP · 4 h | CRBN | bifunctional | 22 | 2.60 | +0.048 | +0.127 | -0.027 | 10.1021/acs.jmedchem.3c00492 |
| CDK6 | CRBN | bifunctional | 10 | 1.87 | -0.770 | -0.176 | -0.576 | 10.1021/acs.jmedchem.9b00871 |
| ERα | CRBN | bifunctional | 25 | 2.73 | +0.184 | +0.058 | +0.170 | 10.1021/acs.jmedchem.4c01521 |
| HPK1 | CRBN | bifunctional | 23 | 2.72 | -0.172 | -0.210 | -0.051 | 10.1021/acs.jmedchem.4c01906 |
| IKZF1 | CRBN | bifunctional_IMiD_series | 14 | 2.37 | +0.515 | +0.231 | +0.418 | 10.1021/acs.jmedchem.3c01823 |
| ITK | CRBN | bifunctional | 17 | 1.99 | -0.134 | -0.140 | -0.417 | 10.1021/acs.jmedchem.2c02078 |
| KRAS G12D | VHL | bifunctional | 12 | 2.00 | -0.266 | +0.189 | -0.545 | 10.1021/acs.jmedchem.3c01622 |
| RET | CRBN | bifunctional | 19 | 3.03 | +0.020 | -0.234 | -0.121 | 10.1021/acs.jmedchem.4c02083 |
| ROS1 | CRBN | bifunctional | 24 | 2.16 | -0.245 | -0.122 | -0.265 | 10.1021/acs.jmedchem.4c01205 |

*Note.* All 10 reviewed cellular series (189 compounds) are bivalent PROTACs or bifunctional IMiD degraders (0 monovalent E3 molecular glues; 9/10 CRBN). Across the initial 21 series (491 canonical compounds), 9 series were excluded whole (209 compounds) and 47 compounds were filtered within the 12 retained series (256 total excluded). Span (log10) denotes the log10 potency range (max minus min pDC50/pEC50) within each reviewed series; −Aff. ρ denotes Spearman correlation using negated Boltz-2 predicted affinity (neg\_boltz2\_affinity). The two non-E3/non-degrader direct biophysical series are analyzed separately and exhibit metric-direction sensitivity: under physics\_affinity\_composite, CDC34A–Ub (n=30) ρ = +0.165 [-0.232, +0.536] and FKBP12–FRB (n=16) ρ = -0.403 [-0.857, +0.172]; under single-term neg\_delta\_e\_ternary (−ΔE), CDC34A–Ub ρ = +0.108 [-0.307, +0.502] and FKBP12–FRB ρ = +0.247 [-0.330, +0.748]. Abbreviations: CRBN, cereblon; DC50, half-maximal degradation concentration; DOI, Digital Object Identifier; E3, ubiquitin ligase substrate receptor; IMiD, immunomodulatory imide drug; ipTM, interface predicted template modeling score; PROTAC, proteolysis-targeting chimera; SAR, structure–activity relationship; ρ, Spearman rank correlation coefficient. Differences are computed from unrounded underlying values.

**Table S4.** Detailed H4 Matched-Group Sensitivity and PanGlue-OncoAtlas Full-Union Filtering & Wild-Type Comparison.

| **Item / Stratum** | **Count / Status** | **Metric 1** | **Metric 2** | **Metric 3** | **Metric 4 / Audit** |
|---|---|---|---|---|---|
| **Panel A: H4 post-hoc within-study matched groups (14 observations across 3 studies, 70 poses)** |  |  |  |  |  |
| **Matched Group** | **High / Low** | **Pre-QC W/T/L** | **Pre Conc.** | **QC Avail.** | **Post-QC W/T/L** |
| VHL / CDO1 · HiBiT | 3 / 1 | 3 / 0 / 0 | 1.000 | 4/4 | 1/2/0 |
| CRBN / IKZF1 · HiBiT | 2 / 1 | 0 / 2 / 0 | 0.500 | 0/3 | No eligible pair |
| CRBN / IKZF1 · ProLabel | 1 / 2 | 0 / 2 / 0 | 0.500 | 0/3 | No eligible pair |
| CRBN / IKZF2 · ProLabel | 1 / 3 | 0 / 3 / 0 | 0.500 | 0/4 | No eligible pair |
| **Panel B: OncoAtlas full-union cBioPortal match ceilings (414,865 samples / 385,845 patient IDs)** |  |  |  |  |  |
| **Filter Scope & Regime** | **Pairs** | **Samples (Union)** | **Sample %** | **Patient IDs** | **Patient ID %** |
| Score ≥ 0.50 (threshold only) | 280 | 101,095 | 24.37% | 93,669 | 24.28% |
| + Top-1 internal QC pass (full 6-E3 union) | 69 | 92,753 | 22.36% | 85,889 | 22.26% |
| + Internal QC, non-classical (full 8-E3 union) | 37 | 71,516 | 17.24% | 66,242 | 17.17% |
| + Internal QC, excl. VHL (full 7-E3 union) | 48 | 76,733 | 18.50% | 70,927 | 18.38% |
| + Internal QC, excl. CypA (full 6-E3 union) | 59 | 90,394 | 21.79% | 83,698 | 21.69% |
| + Same Top-1 internal QC & CRL geometry | 29 | 72,601 | 17.50% | 67,413 | 17.47% |
| Both checks, excluding VHL | 8 | 13,285 | 3.20% | 11,797 | 3.06% |
| Both checks, non-classical (gene-level) | 1 | 2,947 | 0.71% | 2,440 | 0.63% |
| Score ≥ 0.50, explicit variants only | 35 | 39,111 | 9.43% | 36,619 | 9.49% |
| Both checks, explicit variants (5/5 VHL) | 5 | 31,833 | 7.67% | 29,955 | 7.76% |
| Both checks, non-classical explicit variants | 0 | 0 | 0.00% | 0 | 0.00% |
| **Panel C: Five VHL explicit-variant pairs passing both checks vs. KRAS wild-type reference** |  |  |  |  |  |
| **E3 / Explicit Variant** | **Filter Status** | **Variant Score** | **WT Score** | **Selectivity Δ** | **Direction / Audit** |
| VHL / KRAS G12D | Dual-pass | 0.6435 | 0.6556 | -0.0121 | WT > mutant |
| VHL / KRAS G12R | Dual-pass | 0.6213 | 0.6556 | -0.0344 | WT > mutant |
| VHL / KRAS G12V | Dual-pass | 0.6359 | 0.6556 | -0.0198 | WT > mutant |
| VHL / KRAS Q61H | Dual-pass | 0.7201 | 0.6556 | +0.0644 | Q61H > WT |
| VHL / NRAS Q61R | Dual-pass | 0.5886 | No NRAS WT ref. | NA | Unreferenced |

*Note.* CDO1 data come from Table 1 of preprint 10.1101/2024.01.25.576086, subsequently published as Tutter et al. (2025). In panel A, H4 full-length matched CRBN tasks (10 tasks, 50 poses) pass 0/50 internal QC checks and incur 215.8–353.6 mean residue clashes (47–433 per pose) under the static CRL4 9V09 E2/Ub overlay; post-QC VHL–CDO1 ties occur at f\_ub-ready = 0.667. Panel B: Full-union sample and patient-ID counts (verified from the sample-to-patient mapping table) report unconstrained multi-protein coverage alongside the 5-E3 portfolio cap (internal/all 92,753 samples / 85,889 patient IDs vs. 5-E3 cap 91,275 / 84,514). Under the 0.75 × VDW pre-QC check, 2/624 OncoAtlas poses flip pass→fail (OA\_DCAF1\_\_SMARCA2\_BD, OA\_TRIM21\_\_MYCN\_bHLHLZ), shifting internal pairs 69→67 (internal/all 92,753 unchanged; internal/nonclassical 71,516→70,005) while leaving dual-check pairs unchanged at 29→29. Panel C: OncoAtlas database percentages measure computational alteration matches across the 552-study cBioPortal snapshot (179 MSK/IMPACT studies = 286,062 [68.95%], 123 TCGA studies = 44,361 [10.69%]). Symmetric CypA OpenTargets essentiality penalty (80.07%) removes CypA from all 12 sample and patient-ID Pareto points (0/24 budget grid; full-coverage cost rises 1.7026 → 2.0062), whereas the composite budget grid retains 11/24 CypA panels. Showcase CIF DCAF11\_KRAS\_G12D\_model.cif (internal QC pass, ΔE = −101.24 kcal/mol) comes from an independent chirality-corrected run, distinct from the primary Top-50 batch rank-1 pose, which failed post-refinement chirality QC at ΔE = −89.40 kcal/mol. Abbreviations: Avail., available; CIF, Crystallographic Information File; Conc., concordance; CRBN, cereblon; CRL, cullin-RING E3 ubiquitin ligase; CypA, cyclophilin A; E3, ubiquitin ligase substrate receptor; H4, hypothesis 4; ID, identifier; MSK, Memorial Sloan Kettering; NA, not applicable; QC, quality control; TCGA, The Cancer Genome Atlas; VDW, van der Waals; VHL, von Hippel–Lindau protein; W/T/L, wins/ties/losses; WT, wild type. Differences are computed from unrounded underlying values.

**Table S5.** Complete Metadata and Five-Engine Top-1 Interface Hit Matrix for All 105 Core Benchmark Complexes.

| **PDB** | **Release** | **Tier** | **E3 Family** | **Target** | **Modality (Arch→Rev)** | **Stratum** | **Cov** | **Seq/Topo** | **Crop/Mod/Sh** | **B2** | **C1** | **OF3** | **P25** | **PDef** | **Pool** |
|---|---|---|---|---|---|---|---|---|---|---|---|---|---|---|---|
| 3FAP | 2000-09-13 | T0 | FKBP12 | MTOR | MG-macro | classical | N | −/− | −−− | 1 | 1 | 1 | 1 | 1 | 1 |
| 5FQD | 2016-02-24 | T0 | CRBN | CSNK1A1 | MG-mono | classical | N | −/− | −−− | 1 | 1 | 0 | 1 | 1 | 1 |
| 5HXB | 2016-06-29 | T0 | CRBN | GSPT1 | MG-mono | classical | N | −/− | −−− | 1 | 1 | 0 | 1 | 1 | 1 |
| 5T35 | 2017-03-08 | T0 | VHL | BRD4 | PROTAC | nonclas. | N | −/− | −−− | 1 | 1 | 0 | 0 | 0 | 1 |
| 5M37 | 2017-11-15 | T0 | 14-3-3 | CDC25C | MG-mono | nonclas. | N | −/− | −M− | 0 | 0 | 1 | 1 | 0 | 1 |
| 6BOY | 2018-05-30 | T0 | CRBN | BRD4 | PROTAC | nonclas. | N | −/− | −−− | 1 | 0 | 1 | 1 | 1 | 1 |
| 6HR2 | 2019-06-12 | T0 | VHL | SMARCA4 | PROTAC | nonclas. | N | −/− | −−− | 1 | 1 | 1 | 0 | 0 | 1 |
| 6PAI | 2019-09-18 | T0 | DCAF15 | RBM39 | MG-mono | classical | N | −/− | −−− | 1 | 1 | 1 | 1 | 1 | 1 |
| 6Q0V | 2019-11-13 | T0 | DCAF15 | RBM39 | MG-mono | classical | N | −/− | −−− | 1 | 0 | 0 | 0 | 0 | 1 |
| 6UD7 | 2019-12-18 | T0 | DCAF15 | RBM39 | MG-mono | classical | N | −/− | −−− | 1 | 1 | 1 | 1 | 1 | 1 |
| 6UE5 | 2019-12-18 | T0 | DCAF15 | RBM39 | MG-mono | classical | N | −/− | −−− | 1 | 1 | 0 | 1 | 1 | 1 |
| 6OQA | 2020-04-29 | T0 | FKBP12 | CEP250 | MG-macro | nonclas. | N | −/− | −−− | 0 | 1 | 0 | 0 | 0 | 1 |
| 6NV2 | 2020-05-13 | T0 | 14-3-3 | RELA | MG-mono | classical | N | −/− | −M− | 1 | 1 | 1 | 1 | 1 | 1 |
| 6TD3 | 2020-06-17 | T0 | DDB1_direct | CDK12 | MG-mono | nonclas. | N | −/− | C−− | 0 | 0 | 0 | 0 | 0 | 0 |
| 6ZHC | 2020-08-05 | T0 | VHL | BCL2L1 | PROTAC | nonclas. | N | −/− | −−− | 1 | 1 | 0 | 0 | 1 | 1 |
| 7BQV | 2020-08-26 | T0 | CRBN | SALL4 | MG-mono | classical | N | −/− | −−S | 1 | 1 | 1 | 1 | 1 | 1 |
| 6YGJ | 2020-09-16 | T0 | 14-3-3 | MLXIPL | MG-mono | nonclas. | N | −/− | −−− | 1 | 1 | 1 | 1 | 0 | 1 |
| 7JTO | 2021-10-06 | T1 | VHL | WDR5 | PROTAC | nonclas. | N | −/− | −−− | 1 | 0 | 1 | 0 | 0 | 1 |
| 7U0T | 2022-08-03 | T1 | FKBP12 | PPP3CC | MG-macro | nonclas. | N | −/− | −−− | 1 | 0 | 1 | 1 | 0 | 1 |
| 7Z76 | 2022-09-14 | T1 | VHL | SMARCA2 | PROTAC | nonclas. | N | −/− | −−− | 0 | 0 | 0 | 0 | 0 | 1 |
| 8ER6 | 2022-12-28 | T1 | FKBP12 | MTOR | MG-macro | classical | N | −/− | −−− | 1 | 1 | 1 | 1 | 1 | 1 |
| 8BDT | 2023-02-15 | T1 | VHL | BRD4 | PROTAC | nonclas. | N | −/− | −−− | 1 | 1 | 1 | 1 | 0 | 1 |
| 7U8F | 2023-03-08 | T1 | CRBN | IKZF2 | MG-mono | classical | N | −/− | −−− | 1 | 1 | 1 | 1 | 1 | 1 |
| 8G46 | 2023-03-08 | T1 | DCAF16 | BRD4 | MG-mono | nonclas. | Y | −/− | −−− | 0 | 0 | 0 | 0 | 0 | 0 |
| 8B2I | 2023-03-29 | T1 | 14-3-3 | ERRgamma_peptide | MG-mono | nonclas. | Y | −/− | −M− | 1 | 1 | 1 | 1 | 1 | 1 |
| 8OV6 | 2023-05-17 | T1 | DCAF16 | BRD4 | PROTAC→IBG | nonclas. | N | −/− | −−− | 0 | 0 | 0 | 0 | 0 | 0 |
| 8G1P | 2023-07-26 | T2 | VHL | SMARCA2 | PROTAC | nonclas. | N | S/T | −−− | 1 | 1 | 1 | 0 | 0 | 1 |
| 8PPZ | 2023-08-09 | T2 | FKBP12 | MTOR | MG-mono | classical | N | S/T | −−− | 0 | 0 | 0 | 0 | 0 | 1 |
| 8BU1 | 2023-09-13 | T2 | DDB1_direct | CDK12 | MG-mono | nonclas. | N | S/T | C−− | 0 | 0 | 0 | 0 | 0 | 0 |
| 8BU2 | 2023-09-13 | T2 | DDB1_direct | CDK12 | MG-mono | nonclas. | N | S/T | C−− | 0 | 0 | 0 | 0 | 0 | 0 |
| 8BU7 | 2023-09-13 | T2 | DDB1_direct | CDK12 | MG-mono | nonclas. | N | S/T | C−− | 0 | 0 | 0 | 0 | 0 | 0 |
| 8BUA | 2023-09-13 | T2 | DDB1_direct | CDK12 | MG-mono | nonclas. | N | S/T | C−− | 0 | 0 | 0 | 0 | 0 | 1 |
| 8BUD | 2023-09-13 | T2 | DDB1_direct | CDK12 | MG-mono | nonclas. | N | S/T | C−− | 1 | 0 | 0 | 0 | 0 | 1 |
| 8BUE | 2023-09-13 | T2 | DDB1_direct | CDK12 | MG-mono | nonclas. | N | S/T | C−− | 0 | 0 | 0 | 0 | 0 | 1 |
| 8BUN | 2023-09-13 | T2 | DDB1_direct | CDK12 | MG-mono | nonclas. | N | S/T | C−− | 1 | 0 | 0 | 0 | 0 | 1 |
| 8BUQ | 2023-09-13 | T2 | DDB1_direct | CDK12 | MG-mono | nonclas. | N | S/T | C−− | 0 | 0 | 0 | 0 | 0 | 0 |
| 8BUS | 2023-09-13 | T2 | DDB1_direct | CDK12 | MG-mono | nonclas. | N | S/T | C−− | 0 | 0 | 0 | 0 | 0 | 0 |
| 8PC2 | 2023-11-15 | T2 | VHL | FKBP5 | PROTAC | nonclas. | N | −/− | −−− | 1 | 0 | 1 | 0 | 0 | 1 |
| 8QW6 | 2023-12-06 | T2 | VHL | KRAS | PROTAC | nonclas. | N | −/− | −−− | 1 | 0 | 0 | 1 | 0 | 1 |
| 8G66 | 2023-12-13 | T2 | CRBN | CSNK1A1 | MG-mono | classical | N | S/T | −−− | 1 | 1 | 0 | 1 | 1 | 1 |
| 8TBG | 2024-02-07 | T2 | CypA | HRAS | MG-macro | CypA-RAS | N | −/− | −−− | 0 | 0 | 1 | 0 | 0 | 1 |
| 8TNQ | 2024-03-13 | T2 | CRBN | SD40 | MG-mono | nonclas. | N | S/T | −−− | 1 | 0 | 1 | 1 | 1 | 1 |
| 8VL9 | 2024-03-13 | T2 | VHL | CDO1 | MG-mono | nonclas. | N | −/− | −−− | 0 | 0 | 0 | 1 | 0 | 1 |
| 8BTQ | 2024-05-01 | T2 | 14-3-3 | MLXIPL | MG-mono | nonclas. | N | S/T | −−− | 1 | 1 | 1 | 1 | 0 | 1 |
| 8UH6 | 2024-09-11 | T2 | CRBN | PTPN2 | PROTAC | nonclas. | N | −/T | −−− | 0 | 0 | 0 | 0 | 0 | 0 |
| 8WDK | 2024-09-18 | T2 | VHL | WEE1 | PROTAC | nonclas. | N | −/− | −−− | 0 | 0 | 0 | 0 | 0 | 1 |
| 8RQ9 | 2024-09-25 | T2 | CRBN | BRD4 | PROTAC | nonclas. | N | S/T | −−− | 0 | 0 | 0 | 0 | 0 | 1 |
| 9B9W | 2024-11-06 | T2 | DCAF1 | WDR5 | PROTAC | nonclas. | N | −/− | −−− | 0 | 0 | 0 | 0 | 0 | 1 |
| 9CHU | 2024-11-13 | T2 | FKBP12 | PPP3CA | MG-macro | nonclas. | N | −/− | −−− | 1 | 0 | 0 | 0 | 0 | 1 |
| 8YMB | 2025-02-12 | T2 | VHL | BRD4 | MG-macro→PROTAC | nonclas. | N | S/T | −−− | 1 | 1 | 1 | 1 | 1 | 1 |
| 8Q55 | 2025-02-19 | T2 | 14-3-3 | C-RAF_pS259_peptide | MG-mono | nonclas. | Y | S/T | −M− | 1 | 1 | 1 | 1 | 1 | 1 |
| 9BFW | 2025-03-05 | T2 | CypA | KRAS | MG-macro | CypA-RAS | Y | −/− | −−− | 1 | 1 | 1 | 1 | 0 | 1 |
| 9BG4 | 2025-03-19 | T2 | CypA | KRAS | MG-macro | CypA-RAS | N | −/− | −−− | 0 | 0 | 0 | 0 | 0 | 1 |
| 8X7G | 2025-03-26 | T2 | GID4 | BRD4 | PROTAC | nonclas. | N | −/− | −−− | 0 | 0 | 0 | 0 | 0 | 0 |
| 9CO5 | 2025-03-26 | T2 | FKBP12 | MAPRE1 | MG-macro | nonclas. | N | −/T | −−− | 1 | 1 | 0 | 0 | 1 | 1 |
| 9GGN | 2025-04-09 | T2 | KBTBD4 | HDAC2 | MG-mono | nonclas. | N | −/− | −−− | 0 | 0 | 0 | 0 | 0 | 0 |
| 9H59 | 2025-06-25 | T2 | CRBN | NEK7 | MG-mono | nonclas. | N | −/T | −−− | 0 | 0 | 0 | 0 | 0 | 0 |
| 9FVG | 2025-07-09 | T3 | 14-3-3 | MAPT | MG-mono | nonclas. | Y | S/T | −M− | 1 | 1 | 1 | 1 | 1 | 1 |
| 9NFR | 2025-07-09 | T3 | CRBN | VAV1 | MG-mono | nonclas. | N | −/T | −−− | 0 | 0 | 0 | 0 | 0 | 1 |
| 9NGT | 2025-07-09 | T3 | CRBN | MTOR | MG-mono | nonclas. | N | −/T | −−− | 0 | 0 | 0 | 0 | 0 | 0 |
| 9CT8 | 2025-07-23 | T3 | CypA | KRAS | MG-macro | CypA-RAS | N | −/− | −−− | 0 | 0 | 0 | 0 | 0 | 1 |
| 9E3S | 2025-07-23 | T3 | CypA | KRAS | MG-macro | CypA-RAS | N | −/− | −−− | 0 | 0 | 1 | 0 | 0 | 1 |
| 9DWV | 2025-08-06 | T3 | CRBN | PPIL4 | MG-mono | nonclas. | N | −/T | −−− | 1 | 0 | 0 | 0 | 0 | 1 |
| 9DWW | 2025-08-06 | T3 | CRBN | PDE6D | MG-mono | nonclas. | N | −/T | −−− | 0 | 0 | 0 | 0 | 0 | 0 |
| 9GG8 | 2025-08-27 | T3 | 14-3-3 | MAPT | MG-mono | nonclas. | Y | S/T | −M− | 0 | 0 | 1 | 1 | 1 | 1 |
| 9C5V | 2025-10-01 | T3 | DCAF2 | BRD4 | PROTAC | nonclas. | Y | −/− | −−− | 0 | 0 | 0 | 0 | 0 | 0 |
| 9SAF | 2025-10-01 | T3 | CRBN | BRD4 | PROTAC | nonclas. | N | S/T | −−− | 1 | 0 | 1 | 1 | 1 | 1 |
| 9DTW | 2025-10-08 | T3 | FKBP12 | QDPR | PROTAC→MG-mono | nonclas. | N | −/− | −−− | 0 | 0 | 0 | 0 | 0 | 0 |
| 9DU1 | 2025-10-08 | T3 | FKBP12 | BRD9 | PROTAC→MG-mono | nonclas. | N | −/T | −−− | 0 | 1 | 0 | 0 | 0 | 1 |
| 9N88 | 2025-11-05 | T3 | VHL | ERN1 | PROTAC | nonclas. | N | −/− | −−− | 0 | 0 | 0 | 0 | 0 | 1 |
| 9HYB | 2025-11-12 | T3 | VHL | SMARCA2 | PROTAC | nonclas. | N | S/T | −−− | 0 | 0 | 0 | 0 | 1 | 1 |
| 9RK8 | 2025-11-12 | T3 | VHL | KRAS | PROTAC | nonclas. | N | −/− | −−− | 1 | 0 | 0 | 1 | 0 | 1 |
| 9RKC | 2025-11-12 | T3 | VHL | KRAS | PROTAC | nonclas. | N | −/− | −−− | 0 | 0 | 0 | 1 | 0 | 1 |
| 9DUR | 2025-11-19 | T3 | CRBN | MLLT1 | MG-mono | nonclas. | N | −/− | −−− | 0 | 0 | 0 | 0 | 0 | 0 |
| 9OTY | 2025-11-19 | T3 | CRBN | CSNK1A1 | MG-mono | classical | N | S/T | −−− | 1 | 1 | 1 | 1 | 1 | 1 |
| 9SV3 | 2025-12-03 | T3 | VHL | YWHAZ | PROTAC | nonclas. | N | −/− | −−− | 1 | 0 | 1 | 1 | 1 | 1 |
| 9OS2 | 2026-01-28 | T3 | CRBN | G3BP2 | MG-mono | nonclas. | N | −/− | −−− | 0 | 0 | 0 | 0 | 0 | 0 |
| 9YA9 | 2026-02-18 | T3 | CRBN | BCL6 | MG-mono→PROTAC | nonclas. | N | −/− | −−− | 0 | 0 | 0 | 0 | 0 | 0 |
| 9NSN | 2026-03-25 | T3 | DCAF1 | WDR5 | PROTAC | nonclas. | N | −/− | −−− | 0 | 0 | 0 | 0 | 0 | 1 |
| 9W2F | 2026-04-22 | T3 | CRBN | ELAVL1 | MG-mono | nonclas. | N | −/T | −−− | 1 | 0 | 0 | 1 | 1 | 1 |
| 9QW8 | 2026-04-29 | T3 | FKBP12 | BRD4 | PROTAC | nonclas. | N | −/T | −−− | 1 | 0 | 1 | 1 | 1 | 1 |
| 29HG | 2026-05-06 | T3 | FBXO22 | NSD2 | MG-mono | nonclas. | Y | −/− | −−− | 0 | 1 | 0 | 0 | 0 | 1 |
| 29HI | 2026-05-06 | T3 | FBXO22 | NSD2 | MG-mono | nonclas. | Y | −/− | −−− | 0 | 1 | 0 | 0 | 0 | 1 |
| 9S3R | 2026-05-20 | T3 | DCAF16 | SMARCA2 | MG-mono | nonclas. | Y | −/− | −−− | 0 | 0 | 0 | 0 | 0 | 0 |
| 9PLM | 2026-05-27 | T3 | TRIM21 | NUP98 | MG-mono | nonclas. | N | −/− | −−− | 0 | 0 | 0 | 0 | 0 | 0 |
| 21KR | 2026-06-03 | T3 | FKBP12 | WNT3A | MG-macro→Eng-asm | nonclas. | N | −/− | −−− | 0 | 0 | 0 | 0 | 0 | 0 |
| 9PJ1 | 2026-06-17 | T3 | FKBP12 | MTOR | MG-macro | classical | N | S/T | −−− | 1 | 1 | 1 | 1 | 1 | 1 |
| 23SR | 2026-07-01 | T3 | CRBN | CDK2 | MG-mono | nonclas. | N | −/T | −−− | 0 | 0 | 0 | 0 | 0 | 0 |
| 36OK | 2026-07-01 | T3 | CypA | KRAS | MG-macro | CypA-RAS | Y | −/− | −−− | 0 | 0 | 0 | 1 | 0 | 1 |
| 9PTU | 2026-07-01 | T3 | DCAF11 | DDX18 | MG-mono | nonclas. | N | −/− | −−− | 0 | 0 | 0 | 0 | 0 | 0 |
| 9Y61 | 2026-07-15 | T3 | CRBN | NSD2 | PROTAC | nonclas. | N | −/− | −−− | 0 | 0 | 0 | 0 | 0 | 0 |
| 32QS | 2026-07-29 | T3 | TRIM21 | BRD4 | PROTAC | nonclas. | N | −/− | −−− | 0 | 0 | 0 | 0 | 0 | 1 |
| 9OPJ | 2026-07-29 | T3 | CRBN | IRAK4 | PROTAC | nonclas. | N | −/− | −−− | 0 | 0 | 0 | 0 | 0 | 0 |
| 9XZG | 2026-08-05 | T3 | CRBN | ALK | MG-mono | nonclas. | N | −/T | −−− | 0 | 0 | 1 | 0 | 0 | 1 |
| 10DW | 2026-08-12 | T3 | CRBN | KAT2A | MG-mono | nonclas. | N | −/− | −−− | 0 | 1 | 0 | 1 | 1 | 1 |
| 9Y5Z | 2026-09-02 | T3 | CRBN | IKZF2 | MG-mono | classical | N | S/T | −−− | 1 | 1 | 1 | 1 | 1 | 1 |
| 29HO | 2026-09-09 | T3 | VHL | BAZ2B | PROTAC | nonclas. | N | S/T | −M− | 0 | 0 | 1 | 0 | 0 | 1 |
| 36MP | 2026-10-28 | T3 | CRBN | NTAQ1 | MG-mono | nonclas. | Y | −/T | −−− | 0 | 0 | 0 | 0 | 0 | 0 |
| 36JQ | 2026-11-11 | T3 | CypA | KRAS | MG-macro | CypA-RAS | N | −/− | −−− | 0 | 0 | 0 | 0 | 0 | 1 |
| 36KT | 2026-11-11 | T3 | CypA | KRAS | MG-macro | CypA-RAS | Y | −/− | −−− | 0 | 0 | 0 | 0 | 0 | 0 |
| 36KU | 2026-11-11 | T3 | CypA | KRAS | MG-macro | CypA-RAS | Y | −/− | −−− | 1 | 0 | 0 | 0 | 0 | 1 |
| 31VC | 2026-11-18 | T3 | 14-3-3 | KC1A_pS218_peptide | MG-mono | nonclas. | Y | S/T | −M− | 0 | 1 | 1 | 1 | 1 | 1 |
| 31VF | 2026-11-18 | T3 | 14-3-3 | H31_pS29_peptide | MG-mono | nonclas. | Y | S/T | −M− | 1 | 1 | 1 | 1 | 1 | 1 |
| 9XUX | 2026-12-02 | T3 | CRBN | GSPT1 | MG-mono | classical | N | S/T | −−− | 1 | 1 | 0 | 1 | 1 | 1 |
| 21AX | 2026-12-09 | T3 | CypA | KRAS | MG-macro | CypA-RAS | N | −/− | −−− | 0 | 0 | 1 | 0 | 0 | 1 |

*Note.* All 105 core ternary complexes ordered by release tier, RCSB initial\_release\_date, and PDB ID. Top-1 hit columns report matched-coordinate full-MSA default Top-1 DockQ ≥ 0.23 (1 = hit, 0 = miss) across all five open-source co-folding engines plus 30-candidate multi-engine pool coverage (Pool). Abbreviations: Arch→Rev, archived to revised modality (arrows mark the 6 modality reclassifications detailed in Table S6); B2, Boltz-2 (v2.2.1); C1, Chai-1 (v0.6.1); Cov, covalent adduct (Y/N); Crop/Mod/Sh, input quality flags (C = cropped native interface contacts, M = omitted modified interface residue, S = short <150 aa, − = absent; complexes with '−−−' comprise the 85-complex screened cohort); E3, ubiquitin ligase or presenter; Eng-asm, engineered assembly; IBG, intramolecular bivalent glue; MG-macro, macrocyclic molecular glue; MG-mono, monovalent molecular glue; nonclas., non-classical; OF3, OpenFold 3 (OpenBind-0); P25, Protenix v1 (20250630); PDB, Protein Data Bank; PDef, Protenix v1 (default); PROTAC, proteolysis-targeting chimera; Seq/Topo, shared T0/T1 training sequence cluster (S) or topology cluster (T). Differences are computed from unrounded underlying values.

**Table S6.**
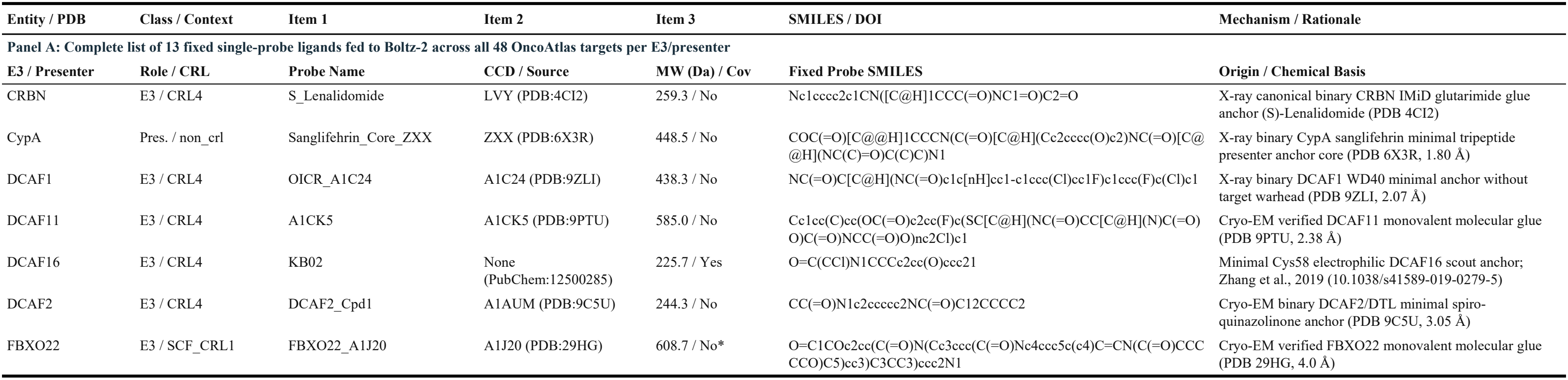
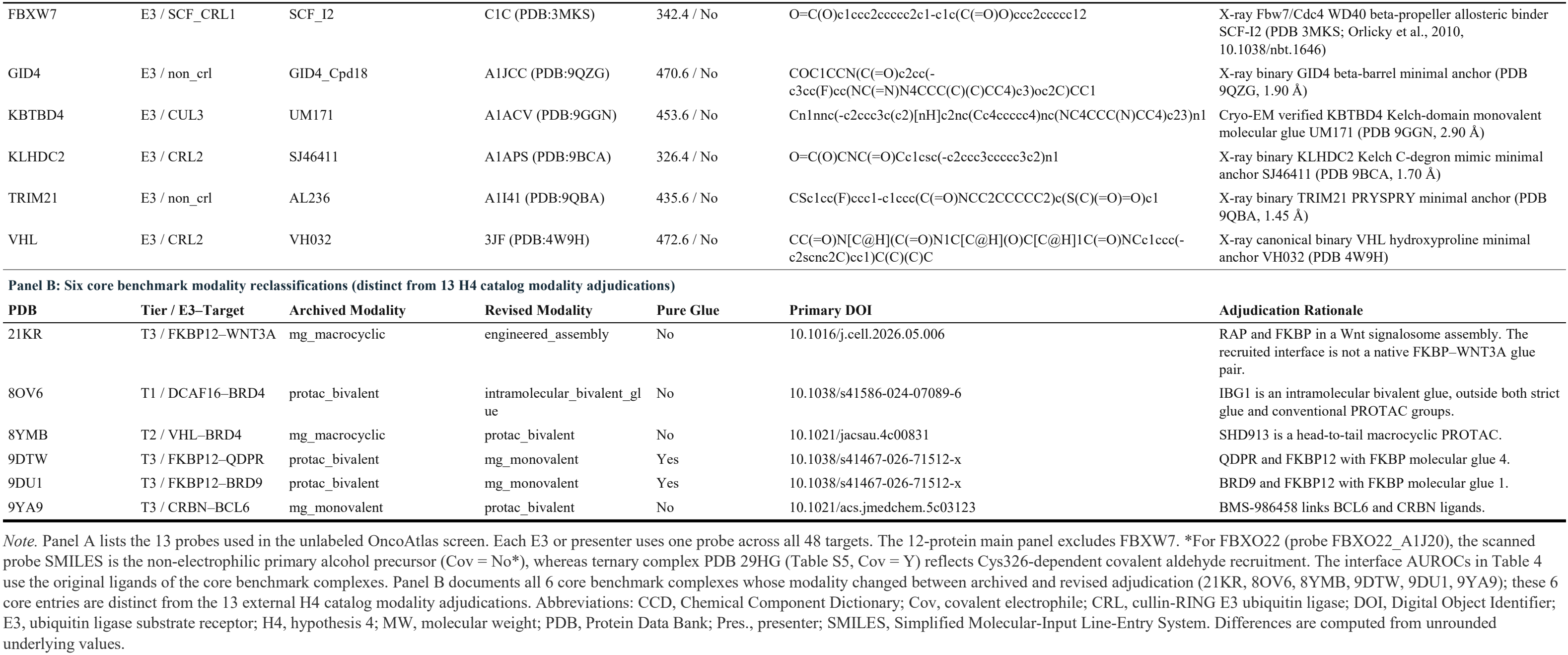
OncoAtlas Thirteen Fixed Single-Probe Ligands (Full SMILES) and Six Core Benchmark Modality Reclassifications.

